# Mapping the mTOR-mediated RNA binding proteome during T cell activation identifies CHMP2A as regulator of translation

**DOI:** 10.64898/2026.12.02.770799

**Authors:** M. Valeria Lattanzio, Anouk P. Jurgens, Koos Rooijers, Nordin D. Zandhuis, Antonia Bradarić, Maïa Nestor Martin, Floris P.J. van Alphen, Carmen van der Zwaan, Arie J. Hoogendijk, Monika C. Wolkers

## Abstract

T cell activation requires rapid and tightly coordinated remodeling of the proteome to secure appropriate T cell differentiation and effector function. A key driver of this process is the mechanistic target of rapamycin (mTOR). mTOR controls protein synthesis in part by regulating the activity of RNA-binding proteins (RBPs). Yet, to date a comprehensive analysis which RBPs are subject to mTOR-mediated regulation is lacking. Here, we mapped the mTOR-regulated RBP proteome in primary human T cells at resting state and upon activation. Using Orthogonal Organic Phase Separation (OOPS), we identified over 900 RBPs that displayed mTOR-sensitive RNA-binding activity. To define which RBPs functionally contribute to mTOR-dependent translation in T cells, we performed a targeted CRISPR-Cas9 screen. This screen identified CHMP2A, a core component of the ESCRT-III machinery, as a novel negative regulator of mTOR-dependent translation regulation in human T cells. Specifically, CHMP2A deletion boosts the T cell effector state and mediates superior target cell killing, albeit at the cost of antigen specificity. Collectively, this study establishes a global resource for mTOR-dependent RBP regulation in T cells and identifies CHMP2A as a critical brake on T cell activity, linking mTOR-mediated translation to T cell effector commitment and cytotoxicity.

## INTRODUCTION

T cells are essential contributors to the adaptive immune response against pathogenic insults and tumors. To achieve clearance of their target cells, T cells undergo profound remodeling of the transcriptome and proteome upon antigen recognition^1–5^. This remodeling supports their clonal expansion, acquisition of cytotoxic function, and differentiation into effector or memory T cells^3,6^. However, when this T cell differentiation program is impaired by aberrant or ill-timed protein expression, T cell responses either become inefficient, or they become too active and induce immunopathology^7,8^. Protein production during T cell activation must therefore be tightly regulated to ensure the right amount and timing of protein expression^1,9^. Indeed, we and others previously reported that T cells display a tightly regulated protein expression program, which is defined by multiple regulatory layers, including transcriptional, post-transcriptional, and translational regulation^1,10–13^. Intriguingly, these and other studies found that transcript abundance only mildly correlates with protein abundance^1,2,9,14^, highlighting a key role of post-transcriptional regulation (PTR) mechanisms in shaping the protein make up of T cells.

Prime mediators of PTR are RNA binding proteins (RBPs). RBPs control the fate of the mRNA by, for instance, regulating RNA splicing, localization, storage, and stability, and ultimately the availability of mRNA for translation ^12,15–18^. However, which RBPs are active in human T cells and how they modulate the proteome - and thus T cell function - is not well understood. Therefore, efforts have been undertaken to map the RNA-binding proteome in T cell lines and human CD4^+^ T cells at steady state^19,20^. We have recently measured the RBProteome in human CD8^+^ T cells^23^. Importantly, we reported a versatility of hundreds of RBP interactions upon T cell activation^23^, as was previously reported for individual RBPs^16,21,22^. However, which signals drive this RBProteome remodeling upon T cell activation is yet to be determined. We therefore questioned whether and how mTOR signaling contributes to the remodelling of the RBProteome.

mTOR signaling is a key signaling node downstream of T cell receptor engagement, regulating cell growth, metabolism, T cell differentiation, and protein synthesis^24–26^. mTOR phosphorylates its targets through its two subunits mTORC1 and mTORC2^27,28^, including kinases and transcriptional regulators, thereby reshaping the transcriptional landscape^21,29,30^. In addition, mTOR signaling regulates post-transcriptional events, such as splicing^31,32^, polyadenylation, and the length of 3’untranslated regions (3’UTRs)^21^. Likewise, mTOR controls translation: mTORC1 phosphorylates the translation inhibitor 4E-BP, which releases translation initiation factors from 4E-BP mediated inhibition^33^. mTORC1 also regulates the RBP activity. For instance, T cell activation results in mTOR mediated phosphorylation of the translation inhibitor LARP1, which then disengages from its target mRNAs, allowing translation to occur^29,34^. Conversely, mTOR-mediated phosphorylation of DDX21 upon T cell activation promotes its interaction with cytokine 3’UTRs to boost translation^21^. Thus, mTOR signaling can both block and induce the RNA binding of RBPs to drive translation. However, to date it is not known whether also other RBPs are also regulated through mTOR signaling, and how such altered RNA binding influences T cell function. A comprehensive analysis of the mTOR-mediated shaping of the RBP landscape is lacking.

To address this question, we generated a comprehensive map of mTOR-dependent RBPs in human T cells with Orthogonal Organic Phase Separation (OOPS)^35,36^. Using Torin-1 to inhibit mTOR singaling, we identified mTOR-dependent regulation of RNA binding in resting T cells and upon T cell activation. To define which mTOR-sensitive RBPs contribute to the mTOR-mediated translation control, we performed a targeted CRISPR-Cas9 screen on translation-regulating RBPs. This screen identified CHMP2A as a negative regulator of mTOR-dependent translation and as a key determinant of T cell effector commitment and cytotoxic function. Collectively, we present a global analysis of RBP kinetics under the control of mTOR in T cells, advancing our understanding of mTOR’s contribution to early T cell activation and revealing new candidate therapeutic targets.

## RESULTS

### Gearing OOPS to study the effect of mTOR signaling on the RBProteome

To study whether and how mTOR signaling influences the RNA-binding protein dynamics in primary human T cells, we employed Orthogonal Organic Phase Separation (OOPS) ^35,36^. Using UV cross-linking and acidic guanidinium thiocyanate-phenol-chloroform (AGPC) phase separation, followed by protein identification with Mass spectrometry (MS), OOPS retrieves protein binding to all classes of RNAs^35,36^ (**Suppl. Fig. 1A**). We first generated in vitro expanded primary human CD8^+^ T cells^16^ (*see Methods*), that were then left untreated (hereafter called ‘resting’), or that were restimulated for 3 hours with α-CD3/α-CD28 (**Fig 1A)**. This short-term T cell activation was in particular of interest to us, because we previously reported profound remodelling of the RNA binding capacity of RBPs at this time point^16,21,22,23^. To measure the effect of mTOR signaling on this remodelling, we treated the T cells with the ATP-competitive mTORC1/mTORC2 inhibitor Torin-1^37^ (**Fig. 1A**). DMSO-treatment was used as control (**Fig. 1A**). Of note, for each UV cross-linking sample to identify RBPs (CL), we included a non cross-linking control (nCL) to capture background measurements (**Fig. 1A**). Lastly, to account for changes in protein expression levels upon T cell activation and/or Torin-1 treatment, we measured the protein content of the total cell lysate (TCL) (**Fig. 1A**). All measurements were performed with 3 biological replicates.

**Figure 1.**
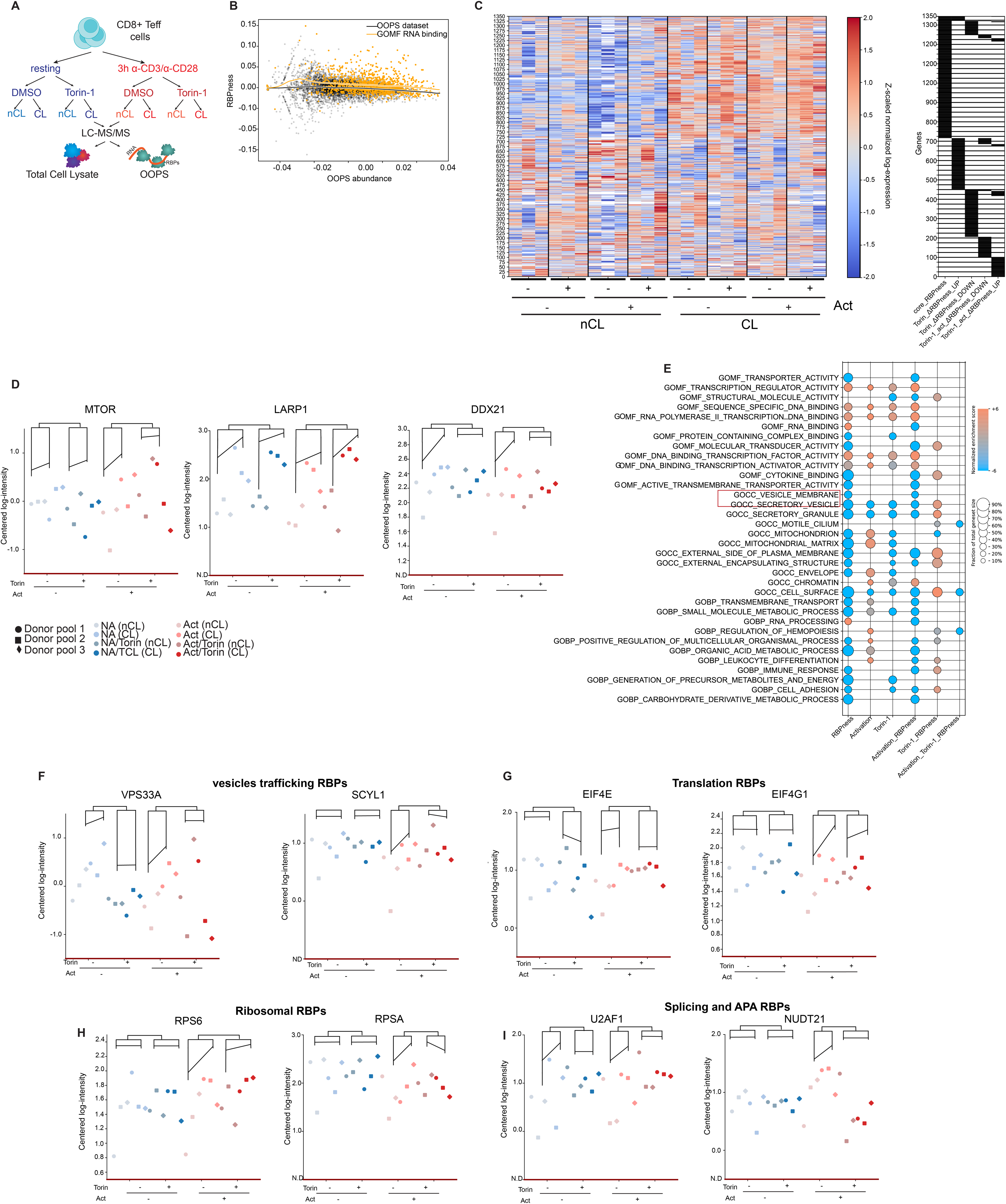
OOPS uncovers mTOR-mediated RNA-binding activity of RBPs in human T cells. **A** Experimental scheme depicting MS sample preparation of total cell lysate (TCL) and OOPS samples from human CD8^+^ T cells, including relevant controls. T cells were cultured for 3h in resting or activated conditions in the presence of Torin-1 or DMSO control. For each condition, samples were crosslinked (CL). Non-crosslinked served as control (nCL). n=3 donor pools. **B** Inferred PROMOGEB coefficients of the RBPness (OOPS-dependent crosslinking effect) versus OOPS abundance (intercept + OOPS-specific abundance) for all genes. Genes annotated with GO term “RNA binding” are highlighted in orange. **C** Heatmap of Z-scaled log-intensity values (per protein) of proteomics measurements across the OOPS samples. Proteins were included when the 90%-credible interval for RBPness was above 0 (core RBPs), or when Torin-1-induced ΔRBPness was above (“UP”) or below (“DOWN”) 0, or when the ΔRBPness between α-CD3/α-CD28 activation and Torin-1-induced samples was above (“UP”) or below (“DOWN”) 0. **D** Protein abundance is indicated as centered log-intensity for individual proteins. Measurements from each donor pool are depicted individually for indicated conditions. Within each lower bracket, a line connects the mean values of the untreated and Torin-treated samples and indicates the direction of change: a horizontal line shows no change. ND = not detected. **E** Geneset-enrichment analysis (GSEA) using KEGG and GO-term gene sets. For each coefficient, a maximum of 8 significantly enriched or depleted gene sets was chosen. The resulting set of gene sets is depicted, showing enrichment or depletion across the biological coefficients of interest. **F-I** Protein abundance for indicated proteins, indicated as centered log-intensity. Within each lower bracket, a line connects the mean values of the untreated and Torin-treated samples and indicates the direction of change: a horizontal line shows no change. ND=not detected.

### Inhibiting mTOR-signaling modulates RBP interactions in human T cells

MS analysis of total cell lysates (TCL) identified ∼8000 proteins (**Suppl. Fig. 1B**). As expected, T cell activation was a key principal component (**Suppl. Fig. 1C**), which included increased expression of hallmark activation markers^16,23^, such as the transcription factors FOS, EGR2, NR4A1, as well as IFNG and TNF (**Suppl. Fig. 1D)**. However, and as previously reported^21,38^, this short-term mTOR inhibition displayed very limited effects on the overall protein abundance, and effects on 5’TOP motif-containing mTOR target proteins were not yet apparent (**Suppl. Fig. 1E, 1F,** *indicated in orange*). Puromycin incorporation assays confirmed the limited effects of mTOR inhibition on the overall translation rate (**Suppl. Fig. 1G**).

We next turned our attention to the OOPS samples to measure the effects of mTOR inhibition on the RBProteome. As previously reported^35,36^, the protein identification from OOPS samples was lower than that from the TCL (**Suppl. Fig. 1H**). Importantly, however, whereas cross-linking had very limited effects on the overall protein abundance measurements from the TCL (**Suppl. Fig. 1I**), the protein composition between cross-linked versus non-cross-linked OOPS samples displayed significant alterations, which were independent of the T cell activation status (**Suppl. Fig. 1J)**. This finding thus confirms the potential of OOPS to measure RNA binding activity. To identify mTOR-sensitive RNA binding of RBP, we employed our in-house built analysis pipeline PROMOGEB^23^. Briefly, PROMOGEB applies generalized linear models (GLMs) in an empirical Bayes setting to raw protein intensity values, returning coefficients for different experimental comparisons, such as OOPS nCL/CL difference (hereafter called RBPness). As expected, proteins with a high RBPness coefficient were strongly enriched for the GO term ‘RNA binding’ (**Fig. 1B**).

OOPS identified 2472 RBPs (28.9% of total detected proteins), of which 888 RBPs had a confidence interval for RBPness higher than 0, defined as *core RBPs* (**Fig.1C, Suppl. Table 1**). We then investigated the RNA binding behavior of RBPs upon mTOR inhibition, not taking the T cell activation status into account (Torin-1 ΔRBPness). Even though the total proteome did not display substantial alterations upon mTOR inhibition (**Suppl. Fig. 1E-F**), OOPS revealed clear Torin-1 sensitive shifts in the RNA binding profile: 473 RBPs displayed decreased RBPness (104 belonged to the *core RBPs*), and 492 RBPs increased their RNA binding (43 belonged to the *core RBPs*) (**Fig. 1C, Suppl. Table 1**). Around 600 proteins (75 *core RBPs)* changed their RBPness upon Torin-1 treatment in activated T cells (Torin-1_act_ΔRBPness) (**Fig.1C**). This included the RBP mTOR, which we previously found increasing its RNA binding upon T cell activation^23^ (**Fig 1D**), and that we here found interacting with RNA in an mTOR-dependent manner (**Fig. 1D)**. The prototypic mTOR-sensitive RBP LARP1 also displayed strong RNA-binding in resting and activated T cells, and as previously reported in HEK293T cells^39^, this interaction is moderately increased upon Torin-1 treatment (**Fig. 1D**). OOPS also confirmed the mTOR-dependent interaction of DDX21 with RNA that we previously reported for cytokine mRNAs^21^ (**Fig. 1D**). Combined, these data validate the robustness of OOPS and the analysis pipeline PROMOGEB to identify mTOR-sensitive RNA-binding proteins.

### mTOR-mediated RNA binding activity occurs for several classes of RBPs

Because mTOR regulates multiple cellular processes, we next asked whether mTOR-dependent RBPs were enriched for specific cellular processes. Intriguingly, and consistent with previous reports on mTOR’s involvement in vesicle trafficking and lysosomal biogenesis^40^, gene set enrichment analysis (GSEA) reported that mTOR-sensitive RBPs were enriched for vesicle trafficking pathways (**Fig. 1E**). Among those, mTOR-sensitive RNA binding was found for VPS33A, a component of the lysosome trafficking to which mTOR localizes^41,42^, irrespective of the T cell activation status (**Fig.1F**). SCYL1, a direct target of mTOR involved in Golgi regulation^43^, was sensitive to mTOR-inhibition only upon T cell activation (**Fig.1F**). Other mTOR target-specific effects on RBP activity were observed for the translation initiation factors EIF4E and EIF4G1 that engaged with RNA upon T cell activation, which could be blocked by mTOR inhibition (**Fig. 1G**). Owing to OOPS identifying RBP interactions with all classes of RNA^35^, we also observed that the ribosomal protein RPS6, a known direct target of mTOR^44,45^, engaged with RNA in an activation- and mTOR-dependent manner, as did RPSA and RPS11, both involved in ribosome biogenesis (**Fig. 1H, Suppl. Table 1**).

mTOR signaling can also affect RBPs involved in splicing and polyadenylation^31^. For instance, whereas RNA binding of the splicing factor U2AF2 was insensitive to mTOR inhibition (**Suppl. Table 1**), its interaction partner U2AF1 was Torin-1 sensitive, as previously reported^31^ (**Fig. 1I**). Similarly, we observed that mTOR regulates the RNA activity of the Cleavage Factor Im (CFIm) complex, which is a critical factor for alternative polyadenylation (APA). In particular, the small subunit NUDT21 and the large subunits CPSF6 and CPSF7 of CFIm complex displayed mTOR-sensitive RBPness in activated T cells (**Fig. 1I, Suppl. Table 1**). In conclusion, OOPS and PROMOGEB identified mTOR-sensitive RBPs, and reveal that mTOR has a widespread but target-specific effect on the RBP-RNA dynamics during early T cell activation.

### A targeted CRISPR-Cas9 screen identifies Torin-1 sensitive regulators of translation

mTOR signaling in T cells is critical for translational control^10,21^. To define which RBPs are involved in mediating the mTOR-dependent translation in T cells, we performed a targeted CRISPR-Cas9 knockout screen for 156 candidate RBPs that we found to display mTOR sensitivity (**Fig. 2A**). Specifically, proteins were selected based on 1) high protein expression (protein abundance (intercept) coefficient > 0), 2) high RBP feature (RBPness > 0.04), and 3) their sensitivity to Torin-1 treatment for RNA binding (-0.04 < Torin-1 ΔRBPness < 0.04) (**Fig. 2A**). As negative controls, we selected 95 proteins that did not display RNA binding (RBPness < -0.04) (**Fig. 2A)**. Additionally, we included 100 non-targeting control guides and 6 positive control genes, including the TCR-dependent positive control LCK and ZAP70 (**Fig. 2B**). The library containing 7 guides (**Suppl. Table 2**) per gene was inserted into the pLenti-Thy1.1 vector and transduced into CD3^+^ T cells. To achieve approximately one sgRNA incorporation per T cell, the transduction efficiency was kept at ∼10% (**Suppl. Fig. 2A**). Thy1.1^+^, MACS-selected T cells were activated for 3 hours with α-CD3/α-CD28, and puromycin was added for the last 10 minutes of activation. To identify translation-regulating RBPs, we FACS-purified 0.56 - 2.15 x 10^5^ T cells from populations with the highest (P1), medium-high (P2), medium-low (P3), and lowest puromycin incorporation (P4), reaching a coverage of > 100 T cells per sgRNA (**Fig. 2C, Suppl. Fig. 2B**). Enriched or depleted sgRNAs were identified with the MaGeCK software^46^ (**Suppl. Table 3**). Non-targeting sgRNAs were equally distributed in the selected populations (**Suppl. Fig. 2C**). To identify the most informative comparative analysis, we assessed the enrichement of the positive control sgRNAs targeting LCK and ZAP70, two key signaling proteins required for T cell activation. Both were exclusively enriched in the comparison between puromycin-high (P1) and puromycin-low (P4) fractions (**Fig. 2D**; **Suppl. Fig, 2D, E, Suppl. Table 2**). Using this comparison, we identified 11 RBPs that were significantly enriched in the puromycin-low population (p-value <0.01), suggesting a role as positive regulators of translation **(Fig. 2D, Suppl. Fig. 2F).** Conversely, 10 RPBs were significantly enriched in the puromycin-high population (p-value <0.01), suggesting that they act as negative regulators (**Fig. 2D, Suppl. Fig. 2F**). In conclusion, the OOPS-informed targeted CRISPR-Cas9 screen identifies mTOR-sensitive RBPs that are potentially involved in translation regulation.

**Figure 2.**
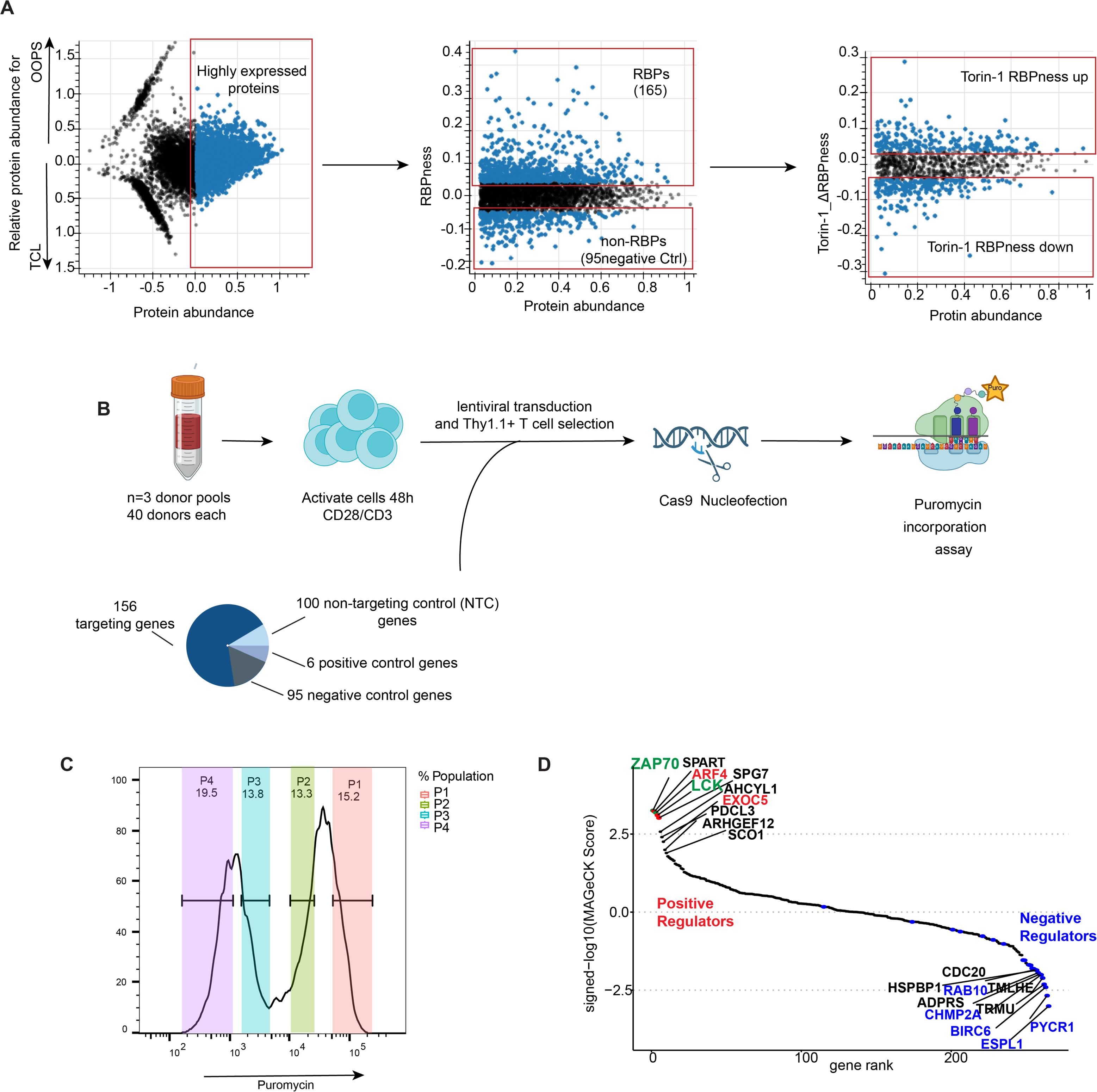
A targeted CRISPR-Cas9 screen to identify mTOR-dependent regulators of translation. **A** Schematic representation of the target gene selection. **B** Workflow of the CRISPR-Cas9 screen, showing the composition of targeted genes. **C** Representative histogram of the gating used for the FACS sorting of T cells, based on puromycin incorporation: P1 (puromycin-high, red), P2 (medium-high, green), P3 (medium-low, blue) and P4 (puromycin-low, purple). **D** MaGeCK analysis ranking target genes (7 sgRNAs per gene) by signed −log10 (MaGeCK score) for comparison between the P1 and P4 populations (n= 3 donor pools). Positive and negative regulators are highlighted in red and blue, respectively, and selected for further validation. Positive controls are highlighted in green.

### CHMP2A regulates translation in a Torin-sensitive manner

To validate identified hits from the CRISPR-Cas9 screen, we followed up on 8 candidates that displayed the largest changes in their mTOR-dependent RBPness (**Fig 3A, Suppl. Fig. 3A**). Seven proteins were previously annotated as RBPs (**Fig. 3A**). Strikingly, and in line with the enrichment of mTOR-dependent RBPs associated with vesicle trafficking (**Fig. 1E**), 6 of the 8 candidates were linked to vesicle trafficking (**Fig. 3A**). Specifically, ARF4, AP4B1, and RAB10 regulate vesicle budding from the Golgi, vesicle transport, or recycling of endocytic vesicles from the plasma membrane, respectively^47,48^. EXOC6, a subunit of the exocytosis complex, mediates the targeting of exocytic vesicles to the plasma membrane^49^. CHMP2A is a core component of the ESCRT-III complex, which is responsible for membrane scission^50^, and the ubiquitin ligase BIRC6 is involved in autophagy ^51^. Lastly, we selected ESPL1, a regulator of cell cycle control, and PYCR1, a mitochondrial enzyme required for proline biosynthesis^52,53^.

**Figure 3.**
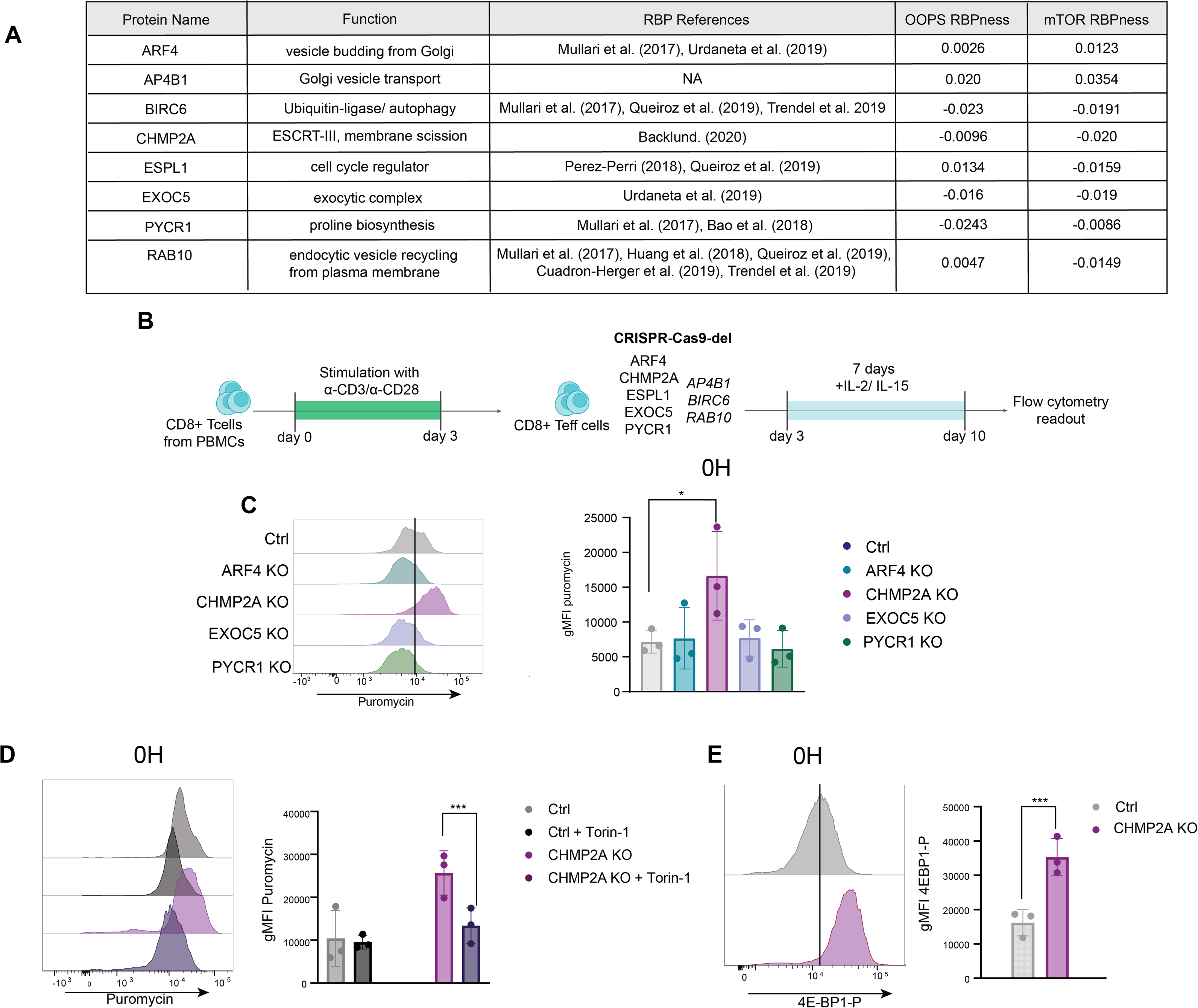
Target validation of mTOR-sensitive RBPs identifies CHMP2A as a negative regulator of translation. **A** Table depicts RBPs used for target validation with molecular function, literature showing their RNA-binding capacity, and the RBPness and Torin1_ΔRBPness coefficient as determined in this study. **B** Experimental setup for target validation. Activated human CD8^+^ T cells were nucleofected with Cas9 RNPs targeting the indicated RBPs. After 7 days of cell culture, cells were analysed by flow cytometry. **C** Representative histogram (left) and gMFI quantification (right) of puromycin incorporation in T cells that were gene-edited for indicated gene. **D** Representative histogram (left) and gMFI quantification (right) of puromycin incorporation in CHMP2A KO or Ctrl CD8^+^ T cells that were treated with Torin-1 or DMSO control. **E** Representative histogram (left) and gMFI quantification (right) of phosphorylated 4E-BP1 in CHMP2A KO and Ctrl CD8+ T cells. **C-E** n= 3 donors. mean ± SD, *p≤0.05; ***p≤0.001, not shown: non-significant (p>0.05). Two-tailed ratio paired Student’s t-test.

Efficient gene editing with individual sgRNAs from the CRISPR-Cas9 screen (**Fig. 3B, Suppl. Fig. 2F**) was confirmed for 4 out of 8 candidates, i.e. ARF4, CHMP2A, EXOC5 and PYCR1 (**Suppl. Fig. 3B**). ESPL1 deletion was lethal for T cells (**Suppl. Fig. 3C**), impeding further downstream analysis. Targeting ARF4, EXOC5, and PYCR1 slightly affected cell viability and count, and lower rates of expansion and decreased viability was only apparent for CHMP2A-KO T cells (**Suppl. Fig. 3D**). Yet, only CHMP2A KO T cells displayed substantially increased translation rates as measured by puromycin incorporation, irrespective of whether they were activated or not (**Fig. 3C, Suppl. Fig. 3E**). Other RBP-deficient T cells did not display changes in total translation rates, except from activated PYCR1 KO T cells that displayed slightly decreased puromycin incorporation (**Fig. 3C, Suppl. Fig. 3E).** This single target validation assay thus indicated CHMP2A as a regulator of translation.

### CHMP2A cooperates with mTOR in controlling translation

We next questioned if the effect of CHMP2A on global translation depended on mTOR signaling. Intriguingly, treating CHMP2A KO T cells for 3 hours with Torin-1 resulted in a substantial reduction of puromycin incorporation (**Fig. 3D**), indicating that CHMP2A regulates global translation via mTOR signaling. One well-known mechanism through which mTOR controls translation is via phosphorylation of 4E-BP1, which releases eIF4E and thereby permits translation initiation^33^. Strikingly, flow cytometric analysis revealed that 4E-BP1 phosphorylation was substantially increased in CHMP2A KO T cells (**Fig. 3E**). Provided that increased 4E-BP1 phosphorylation aligns with the increased puromycin incorporation in CHMP2A KO T cells (**Fig. 3C, Suppl. Fig. 3E**), our data imply that CHMP2A regulates translation in an mTOR-dependent, 4E-BP1-mediated manner, and that CHMP2A acts as a negative regulator of translation in T cells.

### CHMP2A deletion drives an effector-like state and boosts T cell effector function

mTOR signaling can regulate T cell differentiation programs through translational control^24,54,55^. This includes the regulation of transcription factor expression, such as the stem cell-associated transcription factor TCF1^1,56^. To determine whether CHMP2A deletion affects the mTOR-mediated T cell differentiation program, we first measured the expression of TCF1. Intriguingly, CHMP2A KO T cells showed a decrease of TCF1–expressing T cells compared to Ctrl T cells in resting T cells, which reached significance in activated T cells (**Fig. 4A**). Consistent with TCF1 repressing the T cell activation-associated transcription factor T-bet^57^, T-bet expression was significantly increased in resting CHMP2A KO T cells (**Fig. 4B**), and, consequentially, CD27 expression was reduced (**Fig. 4B**). CHMP2A deletion also resulted in slightly increased expression of the late effector-like transcription factor TOX (**Fig. 4C**). Together, this transcription factor signature suggests an increased effector-like T cell phenotype of CHMP2A KO T cells. We therefore next investigated how CHMP2A KO T cells responded to T cell stimulation, by measuring T cell activation markers and their capacity to produce pro-inflammatory cytokines and cytotoxic molecules.

**Figure 4.**
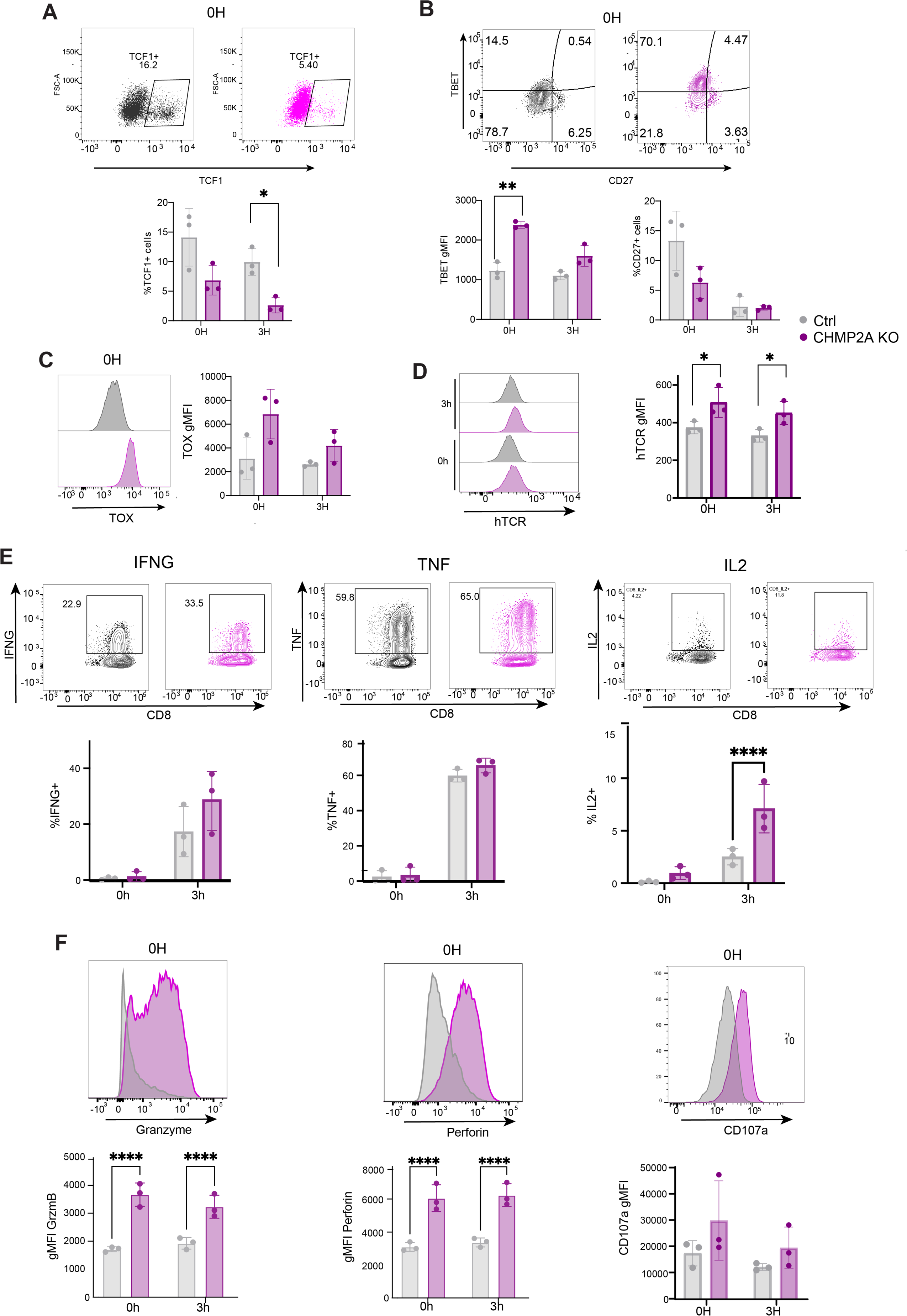
CHMP2A deletion alters the T cell differentiation profile and effector function. **A-D** Expression of (A) TCF1, (B) T-bet and CD27 (C) TOX, and (D) T cell receptor (TCR) in CHMP2A KO and Ctrl CD8^+^ T cells. **E** Representative (top) and compiled data (bottom) of the percentage of IFN-γ^+^, TNF^+^, and IL2^+^ producing cells in CHMP2A KO and crtl CD8^+^ T cells. **F** Representative histogram (top) and compiled data (bottom) of GZMB, Perforin and CD107a expression. **A-F** n=3 donors. mean ± SD, *p≤0.05; **p≤0.01; ****p≤0.0001, not shown: non-significant (p>0.05). Two-tailed ratio paired Student’s t-test.

In resting T cells, TIM3 expression was unaffected, but we observed significantly higher expression of CD69 and LAG3 in CHMP2A KO T cells than in Ctrl T cells (**Suppl. Fig. 4A–B**), suggesting a higher activation status already without activation. T cell activation induced CD69 expression in both CHMP2A KO and Ctrl T cells (**Suppl. Fig. 4A**), but less strongly in CHMP2A KO T cells, possibly due to a higher activation status already in resting T cells. In addition, a higher percentage of CHMP2A KO T cells downregulated TIM3 upon activation compared to Ctrl T cells (**Suppl. Fig. 4C**). Lastly, the surface expression level of hTCR was higher in resting and in activated CHMP2A KO T cells compared to Ctrl T cells (**Fig. 4D**), suggesting that CHMP2A deletion affects hTCR expression.

We next questioned whether the higher activation status of CHMP2A KO T cells influenced the production of effector molecules. CHMP2A KO T cells produced slightly more of the pro-inflammatory cytokines IFNγ, TNF and IL2, which was apparent in the percentage of cytokine-producing cells, and for TNF also on the production per cell basis, defined by the geometric Mean fluorescence intensity (gMFI; **Fig. 4E, Suppl. Fig. 4D**). In line with increased T-bet expression^58^, resting CHMP2A KO T cells also expressed substantially higher protein levels of the T-bet targets Granzyme B, Perforin, and CD107a (**Fig. 4F**), which was sustained upon T cell activation (**Fig. 4F**). Combined, these data indicate that CHMP2A regulates T cell differentiation and the production of effector molecules.

### CHMP2A deficiency unleashes T cell cytotoxicity, but at the cost of specificity

We next questioned whether the increased expression of pro-inflammatory cytokines and cytotoxic molecules rendered CHMP2A KO T cells more responsive to target cells. To test this, we exposed CHMP2A KO and Ctrl T cells to the melanoma cell line Mel888^59^. To allow for antigen-independent, but TCR dependent target cell recognition, Mel888 cells were engineered to express a membrane-tethered α-CD3 single-chain fragment variable antibody at two different levels (hereafter called high α-CD3 Mel888 and low α-CD3 Mel888 (**Fig. 5A**).

**Figure 5.**
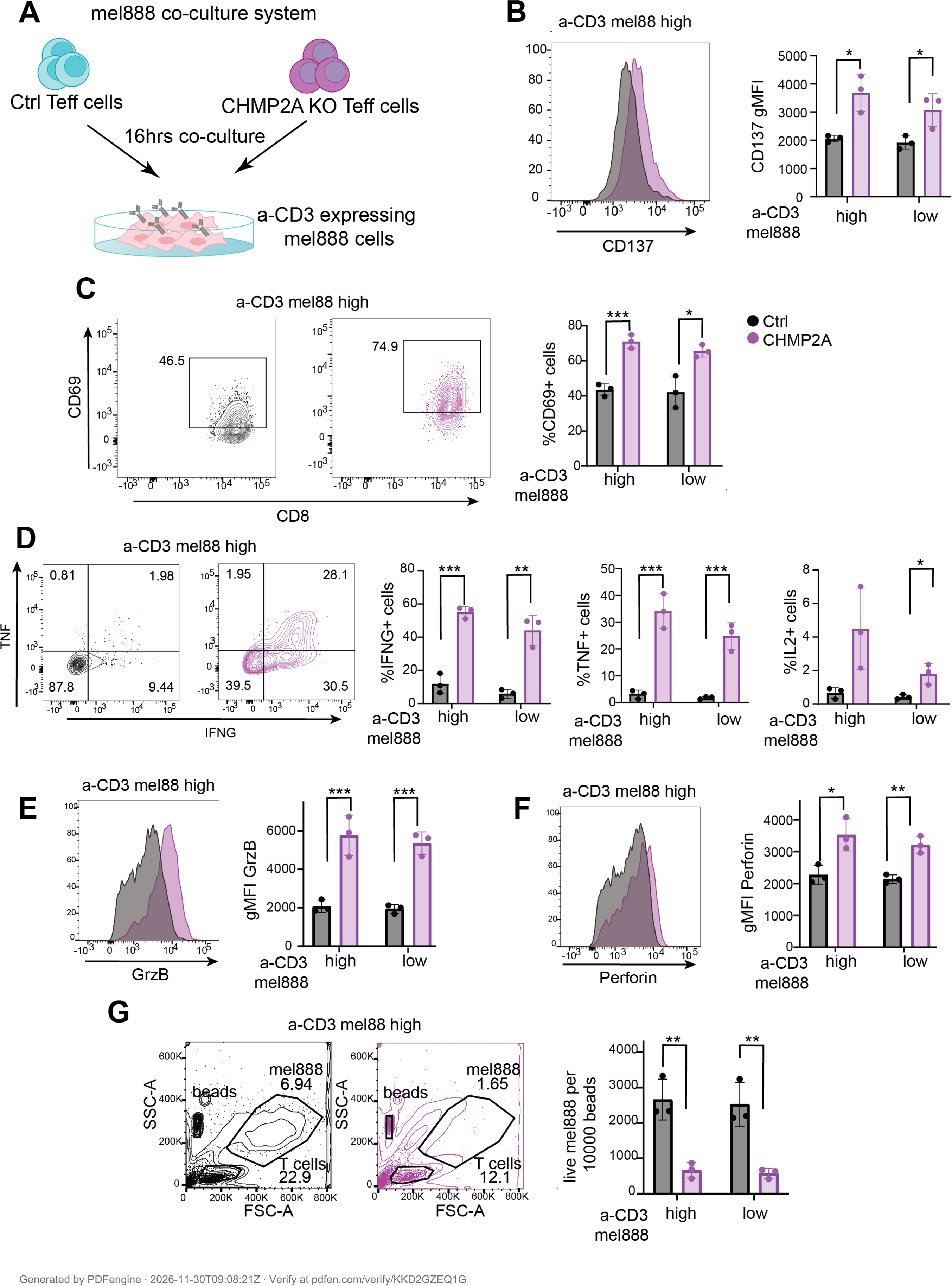
CHMP2A deletion boosts T cell cytotoxicity. **A** Scheme of T cell co-culture of CHMP2A KO or Ctrl T cells with α-CD3 (high and low level)-expressing Mel888 tumor cells. For cytokine and cytotoxic molecule detection, GolgiStop and Monensin were added after 30min. **B** Representative histogram (left) and compiled data (right) of CD137 expression in CHMP2A KO and Ctrl CD8^+^ T cells. **C** Representative (left) and compiled data (right) of the percentage of CD69+ CHMP2A KO and Ctrl CD8+ T cells. **D** Representative (left) and compiled data (right) of the percentage of IFN-γ+, TNF^+^ and IL2^+^ -producing CHMP2A KO and Ctrl CD8^+^ T cells. **E-F** Representative histogram (left) and compiled data (right) of GZMB and Perforin expression. **G** Representative plot (left) of 16hrs of co-culture of CHMP2A KO and Ctrl T cells to measure viability of α-CD3^+^ high Mel888 cells. Quantification (right) of live Mel888 cells per 10.000 counting beads in CHMP2A KO and Ctrl T cells co-culture. **B-G** n=3 donors. mean ± SD, *p≤0.05; **p≤0.01; ***p≤0.001, not shown: non-significant (p>0.05). Two-tailed ratio paired Student’s t-test.

We first measured the expression of T cell activation markers and the cytotoxic status of CHMP2A KO T cells after 16 hours of exposure to Mel888 cells. Flow cytometric analysis revealed that CHMP2A KO T cells expressed higher levels than Ctrl T cells of the canonical activation markers CD137, CD69, CD25 and LAG3 (**Fig. 5B-C, Suppl. Fig. 5A-C**). This increased expression of activation markers was concomitant with a substantial increase of cytokine production (**Fig. 5D, Suppl. Fig. 5D**) and of the cytotoxic molecules Granzyme B and Perforin (**Fig.5 E-F**) by CHMP2A KO T cells, again highlighting that CHMP2A deficiency leads to a higher T cell effector state.

To determine whether this increased effector phenotype of CHMP2A KO T cells also resulted in enhanced killing of the tumor cells, we enumerated the number of viable Mel888 cells after 16 hours of co-culture, using counting beads as a reference (**Fig. 5G**). In line with the sharp increase in expression of effector molecules and cytotoxic markers, CHMP2A KO T cells were substantially more potent in killing target cells than Ctrl T cells, and this was true for both high and low α-CD3 Mel888 target cells (**Fig. 5G**). However, and in line with the elevated activation status already observed in the absence of T cell stimulation (**Fig. 4**), CHMP2A KO T cells also displayed a mild killing capacity against α-CD3 negative Mel888 cells (**Suppl. Fig. 5E**), suggesting that loss of CHMP2A unleashes T cell effector function and cytotoxicity, but at the cost of target cell specificity.

## DISCUSSION

In this study, we report that mTOR signaling tunes the RNA binding activity of > 900 RBPs, thereby substantially expanding our current knowledge of mTOR signaling regulating the intricate RBP network. Importantly, the mTOR-sensitive RBP network also uncovered new biology: mTOR signaling not only promotes T cell activation but also places a brake on the T cell activation program, and it does so through the newly identified mTOR-responsive RBP CHMP2A.

Interestingly, and in line with mTOR signaling shaping also the baseline translation in non-activated T cells^10,60^, Torin-1 sensitive RNA-binding activity of RBPs was not observed in activated T cells, but also in resting T cells. Furthermore, and as confirmed for the previously identified translation-inhibiting mTOR target LARP1 and the translation-boosting mTOR target DDX21^21,29^, mTOR signaling modulates RNA binding for both positive and negative translation regulators. It remains to be determined which changes in RNA binding are directly mediated by mTOR. Provided that mTORC1 signaling is activated by tonic cytokine receptor signaling^60,61^ and by T cell receptor engagement^55,62^, and provided that T cell activation results in profound remodeling of the phospho-proteome^63,64^, we postulate that at least part of the mTOR mediated RBProteome remodeling we observed here occurs through direct phosphorylation of RBPs, as was previously reported for LARP1 and DDX21^21,29^. Irrespective of its mode of action, our study identifies mTOR signaling as a key regulator of RNA binding of RBPs in T cells.

Because OOPS retrieves RBP interactions with all RNA types, we could detect how broadly mTOR-signaling regulated RNA-binding of RBPs. For instance, EIF4E and EIF4G1 interactions with mRNA was Torin-1 sensitive, confirming that mTOR regulates these two proteins to promote protein translation in activated T cells^33,65^. Likewise, mTOR inhibition affected the RNA binding of known mTOR targets RPSA, RPS6, and RPS11^66^, further consolidating that mTOR signaling contributes to ribosome biogenesis. Intriguingly, mTOR itself acts as an RBP in an activation-dependent manner^23^, which OOPS reported to depend on its own kinase activity. mTOR signaling also mediated the RNA binding of RBPs involved in alternative polyadenylation (NUTD21, CPSF6) and splicing (U2AF1). Lastly, mTOR is present in the nucleolus^67^, and regulates the synthesis of multiple rRNAs and tRNAs as well as the processing and stability of mature 18S and 28S rRNAs^67–69^. Even though it awaits further validation, it is therefore conceivable that the observed RNA binding of mTOR could extend to tRNAs and rRNAs. Together, our study presents a valuable resource for follow up studies that address the intricate dynamics of mTOR signaling on RBPs controlling T cell biology.

With a targeted CRISPR-Cas9 screen on mTOR-sensitive translation-regulating RBPs, we identified CHMP2A as mTOR-dependent RNA binder and regulator of translation. CHMP2A was previously found to interact with RNA in other cell types^70^. It is the only component of the ESCRT-III complex regulating vesicle trafficking we found interacting with RNA. Whether CHMP2A acts alone or with other proteins, and whether mTOR signaling alone is sufficient to mediate RNA binding, remains to be determined. The lack of suitable antibodies for immunoprecipitation unfortunately impeded us to answer these interesting questions. It is, however, also possible that CHMP2A’s activity is regulated by RNA, a concept recently coined riboregulation^71^. Irrespective of its exact mode of action, we show that mTOR signaling not only boosts translation but, by regulating the activity of CHMP2A, also drives translation-dampening nodules.

CHMP2A deletion revealed that this protein is involved in defining T cell differentiation programs, Loss of CHMP2A resulted in reduced expression of stem/memory state associated transcription factor TCF1, while boosting the expression of the T cell effector state-related transcription factors T-bet and TOX^58^. This remodelling resulted in higher production of cytokines and cytotoxic molecules and consequentially, an increased killing capacity of CHMP2A KO T cells. Importantly, however, we also observed increased killing in the absence of stimulation, indicating that CHMP2A activity is required to restrain T cell effector function, and may therefore act as a critical contributor in preventing immunopathology. Both its RNA binding capacity and the higher TCR surface expression may contribute to this effect. Of note, TCR surface exposure is regulated by vesicle trafficking^72^. It is therefore tempting to speculate that CHMP2A also plays a role in T cell receptor trafficking, and thereby further regulates the responsiveness of T cells to TCR triggering.

In conclusion, our study provides new insights in the role of mTOR-signaling on the activity of RBPs. It offers a unique resource for studies on RBP dynamics under control of mTOR signaling. Additionally, we identified CHMP2A as a negative regulator of mTOR activity, acting as a rheostat that restrains T cell functionality. Further studies on the mTOR-sensitive RBPs we identified here should help advance our knowledge of the intricate regulation of T cell activation and may therefore help identify therapeutically targetable nodes.

## MATERIALS AND METHODS

### Primary human T cell activation and culture

Peripheral blood mononuclear cells (PBMCs) from anonymized healthy donors were used in accordance with the Declaration of Helsinki (Seventh Revision, 2013) after obtaining written informed consent (Sanquin Blood Supply). For OOPS and the CRISPR-Cas9 screen, PBMCs pooled from 40 donors were depleted of the myeloid fraction through counterflow centrifugal elutriation, resulting in >95% pure lymphocytes. For lentiviral transduction of primary human T cells, single target gene editing and flow cytometry analysis, PBMCs from single donors were isolated through Lymphoprep density gradient separation (Stemcell technologies) and cryo-preserved. T cells were activated with plate-bound α-CD3 (HIT3a, Biolegend) and soluble α-CD28 (CD28.2, Biolegend) as previously described^23^. Briefly, 24-well plates were coated overnight at 4°C with 1 mg/ml anti-mouse IgG2A (RMG2a-62, Biolegend) in phosphate-buffered saline (PBS). The next day, the antibody solution was discarded, and plates were coated overnight at 4°C with 1 µg/ml anti-human α-CD3 (IgG2A isotype, clone HIT3a, Biolegend). PBMCs were thawed by adding them drop-wise to 37°C pre-warmed culture medium (Iscove’s Modified Dubecco’s Medium (IMDM) (GIBCO-BRL) containing L-glutamine and 25mM HEPES, supplemented with 5% FCS, 5% human serum (HS), 2mM L-glutamine, 100 U/ml penicillin G sodium and 100 μg/ml streptomycin sulfate). Cells were incubated for 1h at 37°C before being plated on the α-CD3 pre-coated plates at a density of 1.2×10^6^ cells/well, together with 1 µg/ml α-CD28. After 48 h, cells were harvested and cultured in standing T25/T75 tissue culture flasks (Thermo 361 Scientific) at a density of 1.2×10^6^/mL in culture medium supplemented with 100 IU/mL recombinant human (rh)IL2 (Protech) and 10 ng/mL rhIL-15 (Protech). Culture medium was refreshed every 2-3 days. T cells were cultured for 7 days without TCR triggering before reactivation. This protocol yielded cells comprising 90-95% CD3^+^ T cells that no longer showed features of ongoing T cell activation.

### Orthogonal Organic Phase Separation

The OOPS methodology^35,36^ was adjusted to primary human T cells as previously described^23^. Briefly, 50×10^6^ T cells/sample were cultured in a T25 flask with 1ug/ml α-CD3 (Pelicluster CD3, Sanquin) and 1 μg/mL α-CD28 in culture media for 3h in the presence of Torin-1 (250 nM dissolved in DMSO) or DMSO control (equal v/v percentage 0.05%). Non-activated T cells were cultured for 3h with Torin-1 or DMSO control. Cells were washed twice with ice-cold PBS and resuspended in 4ml ice-cold PBS. For crosslinking (CL), cells were plated on a 150 mm Petri-dish (Nunc™ Petri Dishes, Thermo Scientific) and cross-linked at 254 nm with 150 mJ/cm^2^ using the Stratalinker UV-Crosslinker. Cells were collected in 5 ml ice-cold PBS by careful scraping, washed and pelleted. Dried pellets were homogenized in 5 ml acidic guanidinium-thiocyanate-phenol (Trizol, Thermo Fisher Scientific) in protein-low binding tubes (Eppendorf) and stored at -80°C. To extract RNA-protein-complexes, 1 ml chloroform (1:5 ratio Chloroform:Trizol) was added upon thawing, vortexed at maximum speed, and centrifuged for 15min at 12,000g at 4°C. Aqueous and organic phases were carefully discarded. RNA-protein complex extraction from the interphase was repeated twice for further purification. Protein precipitation from the interphase was performed by adding 9:1 (vol/vol methanol:sample) methanol, followed by vortexing at maximum speed and centrifugation for 10 min at 14,000g at 4°C. Supernatant was removed and pellet stored at -20°C for 24h. RNA-binding protein recovery was performed by resuspending pellets in 100mM TEAB buffer (Sigma-Aldrich) and 1% of SDS (Sigma-Aldrich), and sonicating in ice-cold water for 15min (Branson 2200 Ultrasonic Cleaner), before heating samples for 20min at 95°C and cooling on ice for 2min. Samples were treated with 4ug RNase A/ 1U RNase T1 (both Thermo Scientific) for 4h at 37°C, homogenized in 1ml Trizol and 200ul Chloroform and centrifuged for 15min at 12,000g at 4°C. The organic phase containing proteins was collected and transferred to a new protein low-binding tube. Proteins were precipitated by adding 1350 μl ice-cold methanol per 150μl organic phase and centrifuged at maximum speed for 10min at 4°C. Precipitated proteins were washed with 1ml ice-cold methanol. Pellets were stored at -20°C for up to 1 month.

### Sample preparation for LC-MS/MS

For OOPS samples: precipitated proteins were resuspended in 100µl 100mM TEAB (Fluka) supplemented with 10mM DTT (Thermofischer Scientific), mixed vigorously, and incubated at 56°C for 45 min. After cooling to room temperature (RT), IAA (Thermofischer Scientific) was added to a 20mM final concentration, vigorously vortexed and incubated at RT in the dark for at least 45min. Proteins were digested overnight at RT using 0.5µg Trypsin Gold (Promega). The digestion reaction was quenched by adding TFA (Thermofischer Scientific) until pH of samples was <4.

For TCL samples: Dry pellets containing 1×10^6^ T cells were lysed using 15µl of 1% SDC (BioWorld), 10mM TCEP (Thermofischer Scientific), 40mM CAA (Thermofischer Scientific), 100mM Tris pH 8 (Invitrogen). Lysates were transferred to 0.2µl Bioruptor vials, heated for 5 min at 95°C, and sonicated using a Bioruptor Pico with a 10 cycles 30 sec on/30 sec off program. Three volumes of 50mM ABC (Sigma) containing 250ng Trypsin/LysC (Thermofischer Scientific) was added and lysates were digested overnight at 22°C. The digestion reaction was quenched by adding 10% (v/v) of 10% TFA (Thermofischer Scientific), precipitated SDC was pelleted.

### LC-MS/MS acquisition and raw data processing

50% (v/v) of the tryptic digest was loaded on Evotip (Evosep) according to the manufacturer’s protocol. Peptides were separated on a 15cm × 150μm, 1.5μm Performance Column (EV1137 from EvoSep) with an Evosep One liquid chromatography (LC) system (Evosep) using the 30 samples/day gradient. Peptides were ionized and electrosprayed into a TimsTOF HT mass spectrometer (Bruker). Data were acquired in DIA-PASEF mode, using an MS1 scan range of 100-1700 m/z. For MS2 acquisition, 32 windows were used, with a cycle time of 1.80 sec, and a mass and ion mobility range from 400.0-1201.0 m/z and 0.60-1.60 1/k0, respectively. Collision energy used was 20.00 eV at 0.6 1/k0 and 59 eV at 1.60 1/k0. Raw MS data files were processed using DIA-NN (version 1.8.1). Proteins and peptides were detected by querying the human reference proteome (release 2021.04.22). Standard settings were used, using a generated library-based spectra search. Maximum number of variable modifications was set at 1, and peptide length range to 6-30 amino acids.

### Processing of proteomics data and identification of proteins

Per-peptide quantifications were then used as input for graph algorithms (min-cost-max-flow) to identify the parsimonious set of UniProt proteins explaining the observed peptides. The min-cost-max-flow problem was constrained such that annotated UniProt entries (SwissProt) were preferred over computationally annotated entries (TrEMBL). Also, preference was given to proteins with high evidence level (UniProt field ‘proteinexistence’). Implementation is available at: https://github.com/krooijers-sanquin/2024-proteomics-preprocessing. Clusters of UniProt entries explanatory for peptides were further reduced to their associated gene (HGNC ID); in most cases leading to a single unique gene identifier. We then referred back to observed data in the proteomics samples and summed the observed intensities of all peptides belonging to each gene identifier. A matrix of genes per sample was obtained, which was used for downstream analyses. UniProt data were downloaded as XML file from https://ftp.uniprot.org/pub/databases/uniprot/current_release/knowledgebase/reference_proteomes/Eukaryota/UP000005640/ on 4th of October, 2023 (207933 entries). For exploratory data analysis and PCA, and for comparison of two groups (such as volcano plots, where logFCs and p-values are depicted), DEP^73^ was used. Missing values were imputed using the “manually defined left-shifted Gaussian distribution” method (with parameters shift 1.8, scale 0.3). Significance testing was performed using the Limma (v3.58.1)^74^.

### Linear modeling and Bayesian regression on proteomics data using PROMOGEB

The experimental setup consists of a fully crossed-design matrix across the factors “library type” (either OOPS or TCL), “crosslinked” (either “yes” or “no”), “torin-1-treated” (either “yes” or “no”) and “activated” (either “yes” or “no”). An empirical Bayesian modeling approach was used, where output intensities are modeled as originating from a hurdle-log-normal distribution. This distribution has 3 parameters: mu (expected value), tau (scale parameter) and psi (probability of observing the value versus missing). These parameters are further modeled in a hierarchical fashion as outcomes of biological and technical parameters. The biological parameters link the experimental setup via a design matrix to a coefficient matrix, where each gene is attributed to a set of coefficients. Technical parameters relating abundance to probability of missing values (unique for each sample) and scaling of measured intensity values (unique for each sample) were obtained for all samples using a single fit of likelihood distribution by identifying the maximum a posteriori (MAP) via an adam-optimizer. The empirical Bayes approach was then applied, keeping sample parameters fixed, and generating a full MCMC trace for each individual gene. This approach generated credible intervals for each of the coefficients from the design matrix, for each gene. 40% and 90% highest-probability density (HPD) intervals were stored for further analysis and the full trace was discarded. PROMOGEB is implemented using pymc (v5.11)^75^ and is available at https://doi.org/10.5281/zenodo.20054571 and https://doi.org/10.5281/zenodo.20054469 or at https://github.com/krooijers-sanquin/lattanzio-et-al-t-cell-activation-rbps/tree/main.

### Gene set enrichment analyses

Gene set enrichment analyses (GSEA) on modeled coefficients were performed on the MAP value after model fitting for each coefficient. Gene sets were extracted from MSigDB (v2023.1.PATCH1)^76,77^. Blitzgsea (v1.3.53)^78^ was used to run the analyses. For each shown coefficient, GSEA results were sorted. Tables were pruned by: (i) retaining only significant genesets with an FDR <0.25, (ii) an absolute normalized enrichment score (NES) of at least 2.0, (iii) sorting the remaining genesets by absolute NES and pruning any geneset where the genes in the leading edge overlapped >67% with any geneset with higher NES, and (iv) retaining only the 8 highest ranking (by NES) genesets. Values of gene sets (Fig 1E) are shown regardless of whether each geneset was in the top-8, as long as FDR <0.25.

### Transfection

Lenti-X 293T cells (TaKaRa Bio) were cultured at 37°C and 5% CO_2_ in DMEM containing 4.5g/l D-glucose and L-glutamine, supplemented with 2mM L-glutamine and 10% FCS. Lenti-X cells were plated at 1×10^5^/well in a 6-well plate or 10cm dish (scaled according to surface area) and cultured overnight. The next day, media was replaced with 900µl pre-warmed media. After 30 min, cells were transfected with 4.5µg total DNA, consisting of 1.5µg of sgRNA library plasmid and 0.5µg of each third-generation lentiviral helper plasmid (Creative Biolabs), pre-incubated with GeneJammer (Agilent), according to the manufacturer’s protocol. After 24h, 1 ml media was replaced with fresh pre-warmed media. After 24h and 48h, virus was harvested and filtered through a 0.45 µm filter, snap-frozen using liquid nitrogen and stored at -80°C.

### Bacterial transformation and molecular cloning

The sgRNA library targeting 156 genes with 7 sgRNA per target gene (**Suppl. Table 2)** was cloned into the pLenti-Thy1.1-sgRNA-TagBFP2 plasmid, which was obtained by removing the Cas9 gene from the Lenti-Cas9-gRNA-TagBFP2 plasmid (Addgene, 124774). The RBP library was cloned into the BsmbI restriction site and amplified using electrocompetent Endura cells (Lucigen), according to the manufacturer’s protocol. After transformation, 1:100 of the cells were used for plating, while the remaining transformed bacteria were transferred to a liquid culture and grown overnight at 37°C and 200 rpm.

### Lentiviral transduction and Cas9 nucleofection of primary human T cells

Non-tissue culture treated 24-well plates were coated with 50ng/ml Retronectin (Takara) overnight at 4°C. Wells were washed with 1ml PBS, and 330µl of virus was added per well, defined by prior virus titration to achieve ±10% transduction efficiency. Plates were spun down for 45 min at 4500 (2820 g) at 4°C. Subsequently, 1.2 x 10^6^ T cells preactivated for 48h were harvested, resuspended in STEMMACS (Miltenyi) media with 100 IU/mL recombinant human (rh)IL2 (Protech), 10 ng/mL rhIL-15 (Protech) and lentiboost (Revvity) according to protocol and added to each well. Plates were spun for 5 min at 1000rpm and incubated for 24h at 37°C. For Cas9 nucleofection, T cells were harvested after 24h and washed with PBS. 10×10^6^ T cells were resuspended in 20 μl of P2 buffer and 30µg of Cas9 and electroporated using the 16-well 4D-Nucleofector X strips (Lonza) with pulse code EH100. After electroporation, T cells were cultured in TIL media containing 100 U/ml penicillin G sodium and 100 μg/ml streptomycin sulfate (Sanquin) supplemented with 5% FCS, 5% HS, 2mM L-glutamine, 100 IU/ml rhIL2 and 10 ng/ml rhIL15 (Protech).

### Dead cell removal and Thy1.1 selection

Eleven days after lentiviral transduction, dead cells were removed using the Magnetic-activated cell sorting (MACS) Dead Cell Removal Kit (Miltenyi) according to the manufacturer’s protocol. Subsequently, cells were positively selected by MACS for Thy1.1 expression using the CD90.1 (Thy1.1) microbeads (Miletneyi) according to the manufacturer’s protocol.

### CRISPR screen on translation efficiency

To measure translation efficiency, Thy1.1 expressing T cells were incubated with 5μg/ml Puromycin dihydrochloride (Sigma) in culture media for 10min at 37°C. T cells were then FACS sorted into four populations defined by consecutive gates along puromycin incorporation, spanning from the lowest to the highest signal (**Figure 2C)**. Each gate was set to contain approximately 15% of live single CD8+ T cells. Between 0.56 and 2.15 x 10^5^ T cells were sorted to reach a coverage of >100 T cells per sgRNA, and frozen until further use.

### Library preparation

Library preparation for next-generation sequencing was performed according to the protocol of Wohlhieter *et al.*^79^ Briefly, genomic DNA was extracted from liquid-nitrogen snap-frozen T cell pellets with the PureLink Genomic DNA extraction kit (ThermoFisher) according to the manufacturer’s protocol. A nested PCR was run for 22 cycles to amplify the genomic region of interest. ExoI treatment of the PCR product was performed to remove primers. A second PCR was run for 25 cycles to add a barcode to each sample and to introduce both i5 and i7 indexes. PCR products were run on 2% agarose gel to confirm the correct size and sent for NGS.

### Analysis of the CRISPR screen

To identify RBPs regulating translation, we used the MAGeCK software to quantify and test for the enrichment of guides targeting genes^46^. Barcodes were trimmed from sequencing reads using Cutadapt^80^. Untrimmed reads were discarded. The abundance of sgRNAs was determined by using MAGeCK “count” function. Counts for targeting sgRNAs were normalized to non-targeting sgRNA counts. MAGeCK test function was used to identify statistically significant sgRNAs using the “paired” mode parameter. A p-value < 0.01 was considered statistically significant. Significant hits identified as positive or negative regulators were selected. The R package ggplot2 was used to generate graphs.

### Genetic modification of T cells with Cas9 RNPs

crRNAs were designed in Benchling (https://benchling.com; **Suppl. Table 2**). Cas9 RNP production and T cell nucleofection was performed as previously described^16^. Briefly, Alt-R crRNA and tracrRNA were reconstituted to 100 µM in Nuclease Free Duplex buffer (all IDT). As a negative control, nontargeting negative control crRNA #1 was used (IDT). Oligos were mixed at equimolar ratios (i.e. 4.5 μl total crRNA + 4.5 μl tracrRNA) in nuclease-free PCR tubes and denatured by heating at 95°C for 5 min. Nucleic acids were cooled down to room temperature prior to mixing them with 30 µg Alt-R™ S.p. Cas9 Nuclease V3 (IDT) to produce Cas9 ribonuclear proteins (RNPs). Mixture was incubated at room temperature for at least 10 min prior to nucleofection. For nucleofection, human CD3+ T cells activated for 48 h with α-CD3/α-CD28 were washed twice with PBS and resuspended in 20μl P2 buffer (Lonza). Cells were electroporated in 16-well strips in a 4D Nucleofector X unit (Lonza) with program EH100 for human T cells and P2 buffer. Knockout efficiency was determined 5 d after electroporation by Western blot.

### Immunoblot Staining

Cell lysates (1×10^6^ cells/sample) were prepared by standard procedures with RIPA lysis buffer. Proteins were separated on a 4–12% SDS/PAGE and transferred onto a nitrocellulose membrane by iBlot (Thermo). Mouse monoclonal α-ARF4 (11673-1-AP), α-CHMP2A (10477-1-AP), α-EXOC5(17593-1-AP), α-PYCR1 (13108-1-AP, all Proteintech) were used. As household genes, α-H3 (SC-10809, Santa Cruz) and α-tubulin (T6199, Sigma) were used. Primary antibody incubations were followed by goat α-rabbit-HRP (4050-05) or goat α-mouse-HRP (1031-05, both Southern Biotech). Imaging was performed using ChemiDoc and Image Lab software (both Bio-Rad).

### T cell reactivation

For T cell reactivation experiments, T cells were stimulated with 1μg/ml soluble α-CD3 (Pelicluster CD3, Sanquin) and 1μg/mL soluble α-CD28 (CD28.2, Biolegend) in culture media. For intracellular protein measurements, 1μg/mL brefeldin A (BD Bioscience) and 1μg/mL Monensin (Invitrogen) was added for the last 2h of activation. CD107a expression was measured by adding anti-CD107a (H4B3, BD Bioscience) from the start of T cell activation. To measure translation efficiency, T cells were incubated with 5μg/ml Puromycin dihydrochloride (Sigma) in culture media for 10min at 37°C.

### T cell co-culture with tumor cells

For co-culture experiments, a modified Mel888 line expressing a membrane-tethered anti-CD3 single-chain variable fragment (scFv) of the OKT3 clone^23^ was used. 15,000 Mel888 cells with high or low α-CD3 expression were seeded per well on a 96-well flat-bottom tissue-culture plate. After 4h, 15,000 CD8^+^ T cells were added in culture medium containing 50U/ml IL-2 to achieve a 1:1 effector: target ratio. Plates were centrifuged at 10g for 1 min without brake and incubated at 37°C. For cytokine measurements: After 30 min, 1 μg/mL GolgiStop (BD Biosciences) and 1 μg/mL Monensin (BD Bioscience) was added. Cells were incubated at 37°C for 16h, and cytokine production was assessed by intracellular staining (see below). Target cell killing was determined by collecting all adherent and non-adherent cells after 16h of co-culture. Target cell viability was measured with Precision Count Beads (Biolegend).

### Flow cytometry

T cells were washed with FACS buffer (PBS containing 1% FBS and 2 mM EDTA) and labeled for 20 min at 4°C with α-CD4 (SK3), α-CD8 (SK1), α-CD69 (FN50), α-TIM3 (73D, all BD Horizon), and α-LAG3 (11C365), α-hTCR (IP26), α-CD25 (BC96), and α-CD27 (O323, all Biolegend). Dead cells were excluded with Near-IR (Life Technologies). For intracellular staining, cells were fixed and permeabilized with Cytofix/Cytoperm kit (BD Biosciences) and stained with α-IFN-γ (B27, BD Horizon), α-TNF (MAb11, BD Bioscience), α-IL2 (MQ1-17H12, BD Horizon), α-GrzB (GB11, BD Horizon), α-Perforin (RMG2a-62, Biolegend). Puromycin was stained with anti-Puromycin (12D10, Sigma). For transcription factor expression analysis, cells were fixed and permeabilized with eBioscience™ Foxp3/ Transcription Factor Staining Buffer Set (Invitrogen) prior to staining with α-TCF1 (C63D9, Santa Cruz Biotechnology), α-Tbet (4B10, Biolegend) and α-TOX (REA473, Mintenyi) antibodies. For phospho-flow cytometry, cells were fixed with IC Fixation Buffer (eBioscience) for 10 min at 37°C and permeabilized with 90% ice-cold methanol for 30 min at 4°C. Cells were stained with α-p-4E-BP1 (V3NTY24, eBioscience) for 1h at RT.

### Statistical analysis and data visualization

Flow-cytometry results are shown as mean ± SD. Statistical analysis was performed in GraphPad Prism (version 9.1.1), with a two-tailed ratio paired or unpaired Student’s t-test when comparing two groups. p values < 0.05 were considered statistically significant. Data were visualized with GraphPad Prism (version 9.1.1).

## ACKNOWLEDGEMENTS

We thank the Sanquin Flow cytometry facility, and N. Kragten and A. Guislain for technical help.

## Author contributions

Conceptualization: MVL, APJ, MCW. Investigation: MVL, APJ, KR, NZ, AB, MNM, FPJA, CVDZ, AJH. Resources: MVL, APJ, FPJA, CVDZ, AJH. Data analysis and curation: MVL, APJ, KR, NZ. Methodology: MVL, APJ, KR, NZ, AJH, MCW. Software: KR, NZ. Formal analysis: KR, NZ. Visualization: MVL, APJ, KR, NZ. Validation: MVL, APJ, AB, MNM. Project administration: MVL, APJ. Writing-original draft: MVL, APJ, KR, MCW. Writing-review & editing: MVL, APJ, KR, MCW. Funding acquisition, supervision: MCW.

## Data, Code, and Materials Availability

All data and code needed to evaluate and reproduce the results in the paper are present in the paper and/or the Supplementary Materials. PROMOGEB code and scripts have been deposited on GitHub (https://github.com/krooijers-sanquin/lattanzio-et-al-t-cell-activation-rbps) and Zenodo (https://doi.org/10.5281/zenodo.20054571). Pre-processing scripts of proteome datasets have been deposited on GitHub (https://github.com/krooijers-sanquin/2024-proteomics-preprocessing) and Zenodo (https://doi.org/10.5281/zenodo.20054469). This study did not generate new materials.

## Supplementary figure legends

**Suppl. Fig.1. Total proteome analysis of Torin-1 T cells upon activation. A** Scheme of the OOPS workflow. CD3^+^ T cells were pelleted and lysed with Trizol. RNA-protein complexes located in the interphase were isolated by 3 rounds of acid guanidinium thiocyanate-phenol-chloroform extraction (AGCP). RBPs were retrieved by RNase treatment. **B** Total number of proteins detected in TCL samples. **C** PCA plot of TCL samples, using the top 500 variable proteins. **D** Volcano plots of TCL samples. Genes that are up- or down-regulated upon T cell activation with α-CD3/α-CD28 for 3hrs are indicated. **E-F** Volcano plots of TCL samples depicting up- and down-regulated genes upon Torin-1 treatment in resting (E) or in activated T cells (F). In orange, proteins containing TOPs motifs are depicted. **G** Representative histogram (left) and compiled data (right) of puromycin incorporation in Torin-1 and DMSO treated T cells during the first 3h of T cell activation. **H** Number of proteins detected in OOPS samples. **I-J** Volcano plots showing effects of crosslinking (CL vs non-crosslinking, nCL) in resting (left) and activated T cells (right) in TCL (I) or OOPS (J) T cells.

**Suppl. Fig. 2. mTOR-dependent RBPs identified by a targeted CRISPR-Cas9 screen. A** Frequency of Thy1.1^+^ cells 7 days after lentiviral transduction. **B** Number of FACS-sorted T cells from the indicated puromycin-expressing population. **C** Non-target control (NTC) sgRNA counts in all 4 puromycin-expressing populations. **D** sgRNA counts normalized to NTC, sgRNAs for NTC, sgRNA targeting guides, positive controls, and negative controls in P1 and P4 populations. **E** Log2FC of ZAP70 and LCK sgRNAs counts in the indicated population comparisons. Log2FC of NTC sgRNAs is shown as control. **F** Counts normalized to NTC sgRNAs for identified potential positive and negative regulators of mTOR-dependent protein translation.

**Suppl. Fig. 3. Validation of mTOR-sensitive RBPs from targeted CRISPR-Cas9 screen. A** Protein abundance indicated as centered log-intensity for indicated proteins. Within each lower bracket, a line connects the mean values of the untreated and Torin-treated samples and indicates the direction of change: a horizontal line shows no change. ND=not detected. **B** Validation of CRISPR-Cas9 gene0editing for indicated RBPs by immunoblot. D indicates individual donors. **C** Representative flow cytometry plot of ESPL1 KO and Ctrl T cells to measure cell viability. **D** Cell count (left) and cell viability (right) of T cells deficient for the indicated protein. **E** Representative histogram (left) and gMFI quantification (right) of puromycin incorporation in indicated T cells at 3 hrs activation. **D-E** n=3 donors. donors mean ± SD. Not shown: non-significant (p>0.05). Two-tailed ratio paired Student’s t-test.

**Suppl. Fig. 4. Flow cytometric phenotyping of CHMP2A KO CD8^+^ T cells. A-C** Percentage (left) and gMFI (right) of CD69 (A), LAG3 (B), TIM3 (C) expression of CHMP2A KO and Ctrl CD8^+^ T cells. **D** gMFI of IFN-γ, TNF and IL2 expression in CHMP2A and Ctrl CD8^+^ T cells. **A-D** n=3 donors. mean ± SD, *p≤0.05; ****p≤0.0001, not shown: non-significant (p>0.05). Two-tailed ratio paired Student’s t-test.

**Suppl. Fig 5. CHMP2A KO phenotyping in co-culture system. A-B** gMFI of CD69 (A) and CD25 (B) expression in CHMP2A KO and Ctrl CD8^+^ T cells. **C** Percentage (left) and gMFI (right) of LAG3 expression in CHMP2A and Ctrl CD8^+^ T cells. **D** gMFI of IFN-γ and TNF expression in CHMP2A and Ctrl CD8^+^ T cells. **E** Quantification of live control α-CD3 negative Mel888 cells per 10.000 counting beads cocultured with CHMP2A KO or Ctrl T cells. **A-E** n=3 donors, mean ± SD, *p≤0.05; **p≤0.01; ***p≤0.001, not shown: non-significant (p>0.05). Two-tailed paired ratio Student’s t-test.

