## Supplemental figures for "Mapping the mTOR-mediated RNA binding proteome during T cell activation identifies CHMP2A as regulator of translation"

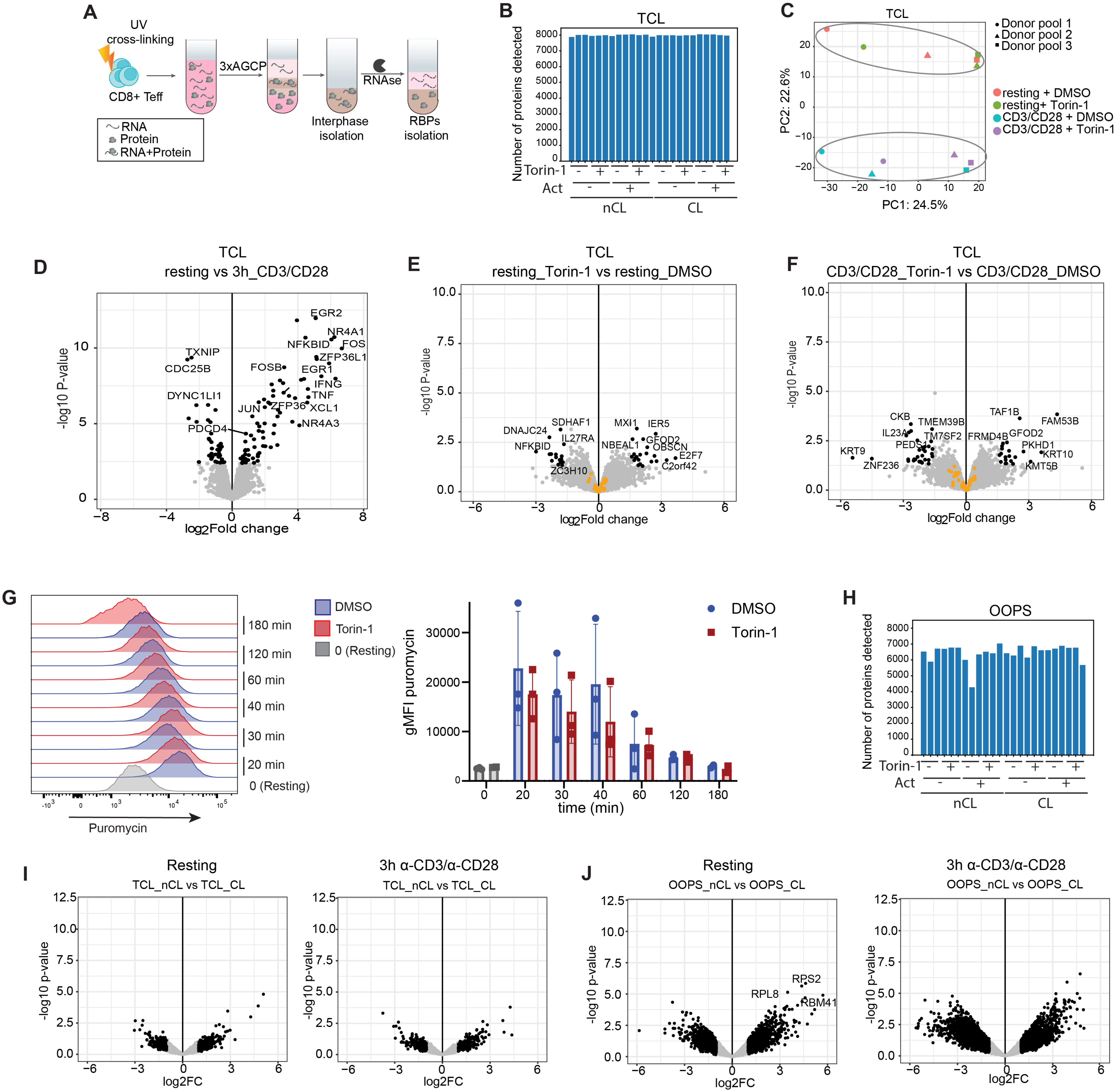

A
UV cross-linking
CD8+ Teff
3xAGCP
Interphase isolation
RNAse
RBPs isolation
RNA
Protein
RNA+Protein

B
TCL
Number of proteins detected
8000
7000
6000
5000
4000
3000
2000
1000
0
Torin-1 - + - + - + - +
Act - + - +
nCL CL

C
TCL
PC2: 22.6%
20
10
0
−10
−20
−30 −20 −10 0 10 20
PC1: 24.5%
Donor pool 1
Donor pool 2
Donor pool 3
resting + DMSO
resting+ Torin-1
CD3/CD28 + DMSO
CD3/CD28 + Torin-1

D
TCL
resting vs 3h_CD3/CD28
-log10 P-value
10
5
0
−8 −4 0 4 8
log2Fold change
EGR2
NR4A1
NFKBID
FOS
TXNIP
ZFP36L1
CDC25B
FOSB
EGR1
IFNG
DYNC1LI1
TNF
ZFP36
JUN
XCL1
PDCD4
NR4A3

E
TCL
resting_Torin-1 vs resting_DMSO
-log10 P-value
10.0
7.5
5.0
2.5
0.0
−6 −3 0 3 6
log2Fold change
SDHAF1
DNAJC24
IL27RA
NFKBID
ZC3H10
MXI1
IER5
GFOD2
NBEAL1
OBSCN
E2F7
C2orf42

F
TCL
CD3/CD28_Torin-1 vs CD3/CD28_DMSO
-log10 P-value
10.0
7.5
5.0
2.5
0.0
−6 −3 0 3 6
log2Fold change
CKB
TMEM39B
IL23A
TM7SF2
PEDS1
KRT9
ZNF236
TAF1B
FAM53B
FRMD4B
GFOD2
PKHD1
KRT10
KMT5B

G
180 min
120 min
60 min
40 min
30 min
20 min
0 (Resting)
-10³ 0 10³ 10⁴ 10⁵
Puromycin
DMSO
Torin-1
0 (Resting)
gMFI puromycin
30000
20000
10000
0
0 20 30 40 60 120 180
time (min)
DMSO
Torin-1

H
OOPS
Number of proteins detected
8000
7000
6000
5000
4000
3000
2000
1000
0
Torin-1 - + - + - + - +
Act - + - +
nCL CL

I
Resting
TCL_nCL vs TCL_CL
-log10 p-value
12.5
10.0
7.5
5.0
2.5
0.0
−6 −3 0 3 6
log2FC
3h α-CD3/α-CD28
TCL_nCL vs TCL_CL
-log10 p-value
12.5
10.0
7.5
5.0
2.5
0.0
−6 −3 0 3 6
log2FC

J
Resting
OOPS_nCL vs OOPS_CL
-log10 p-value
12.5
10.0
7.5
5.0
2.5
0.0
−6 −3 0 3 6
log2FC
RPS2
RPL8
RBM41
3h α-CD3/α-CD28
OOPS_nCL vs OOPS_CL
-log10 p-value
12.5
10.0
7.5
5.0
2.5
0.0
−6 −3 0 3 6
log2FC

### Supplemental Figure 2

Lattanzio et al.

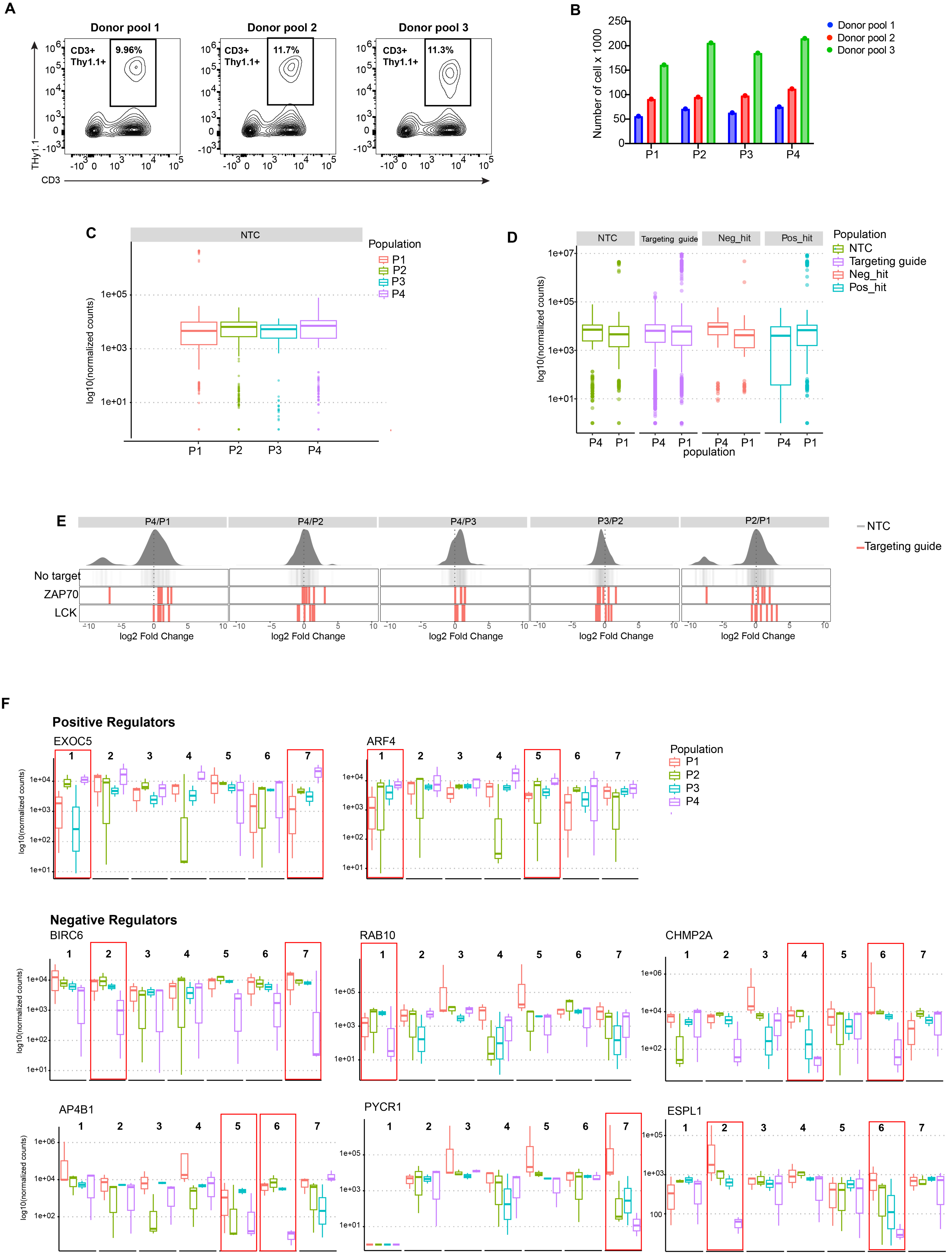

### Supplementary Fig 3


Lattanzio et al.


**A**

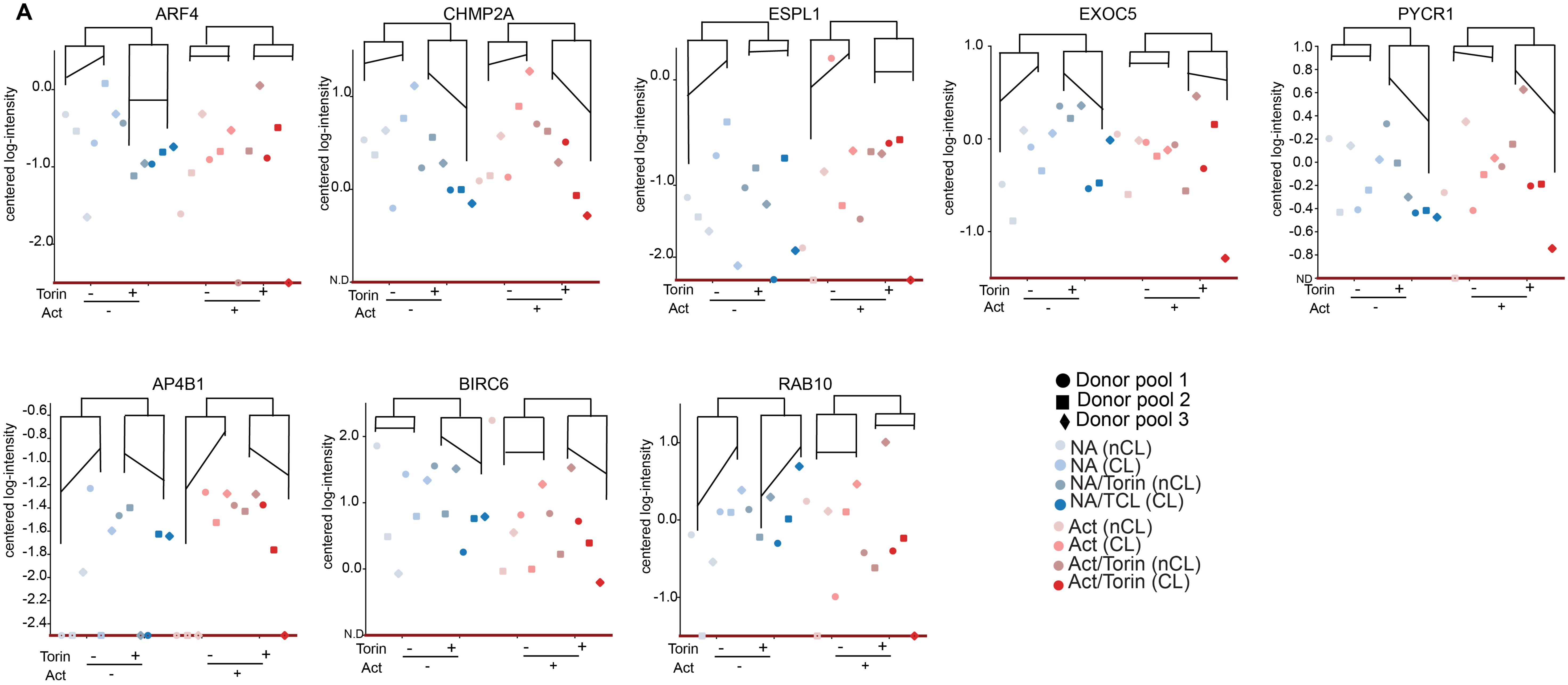



**B**

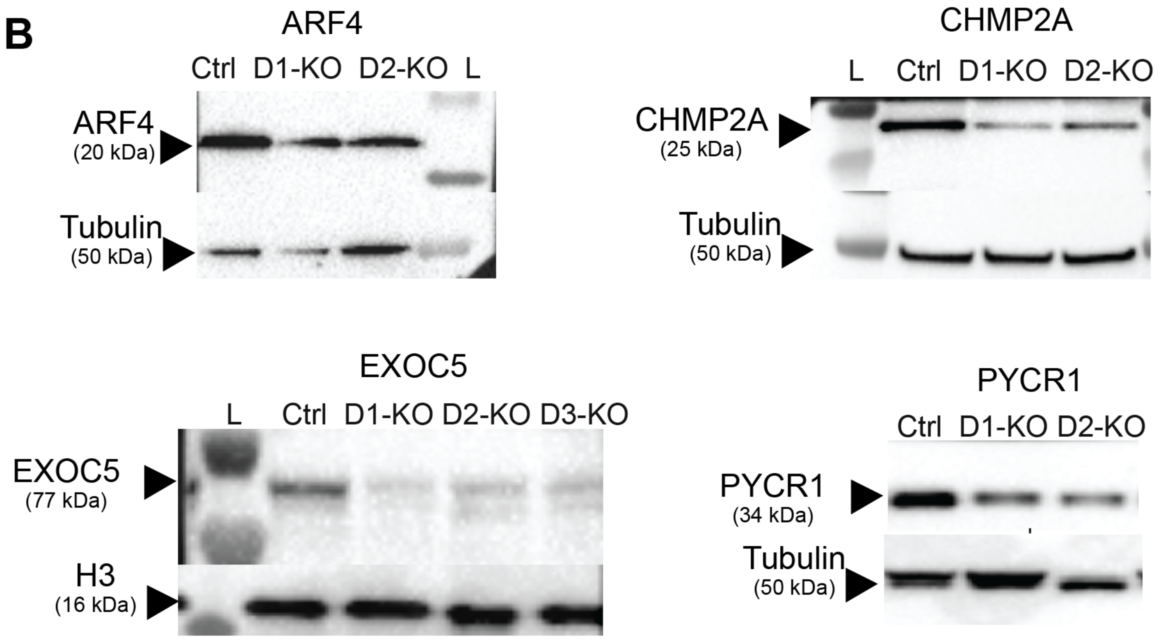



**C**

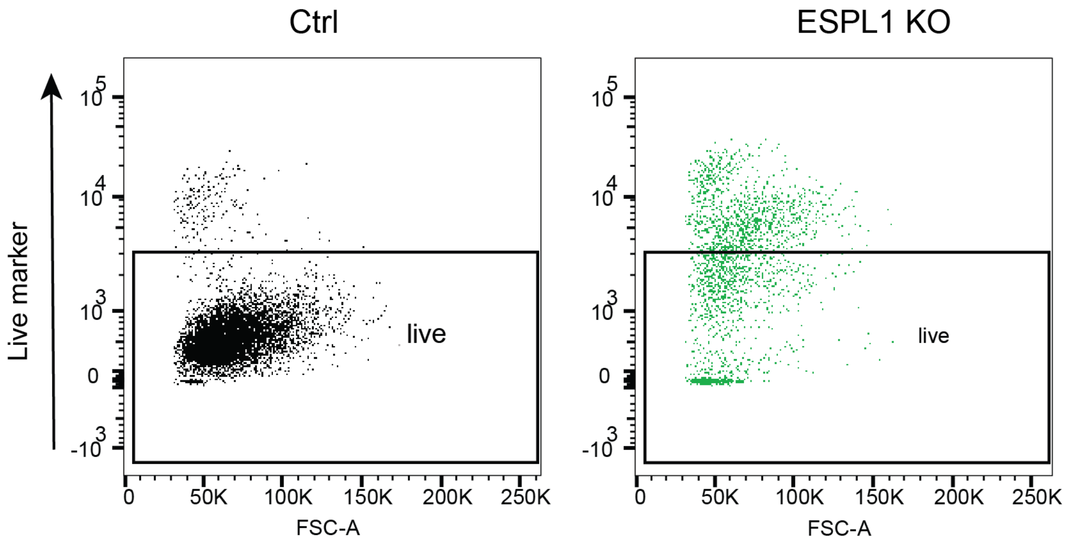



**D**

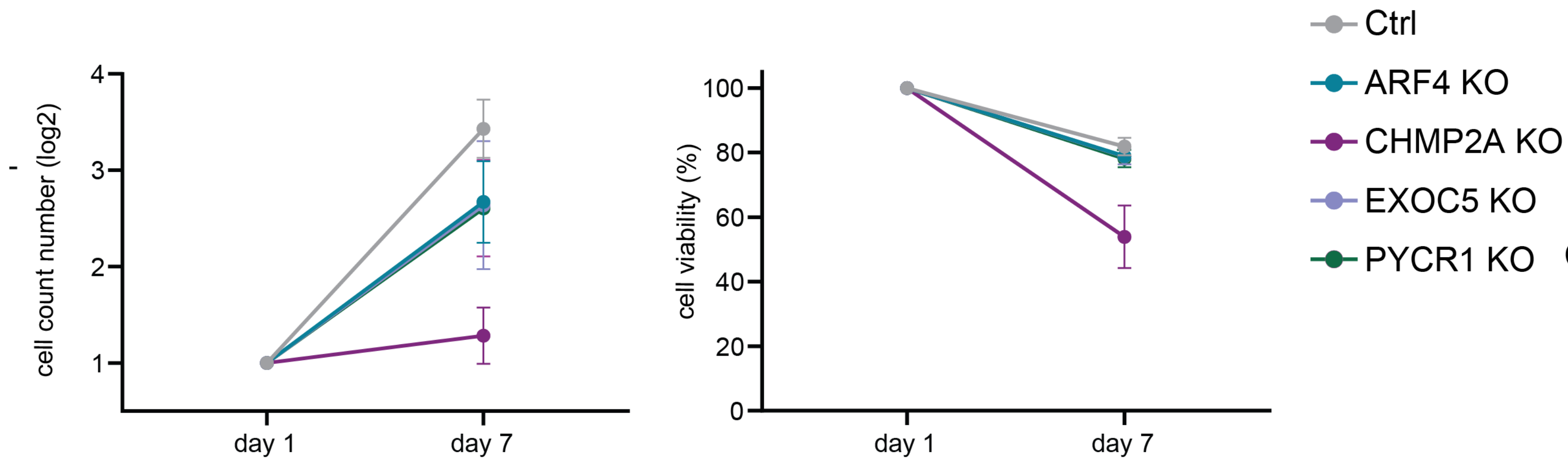



**E**

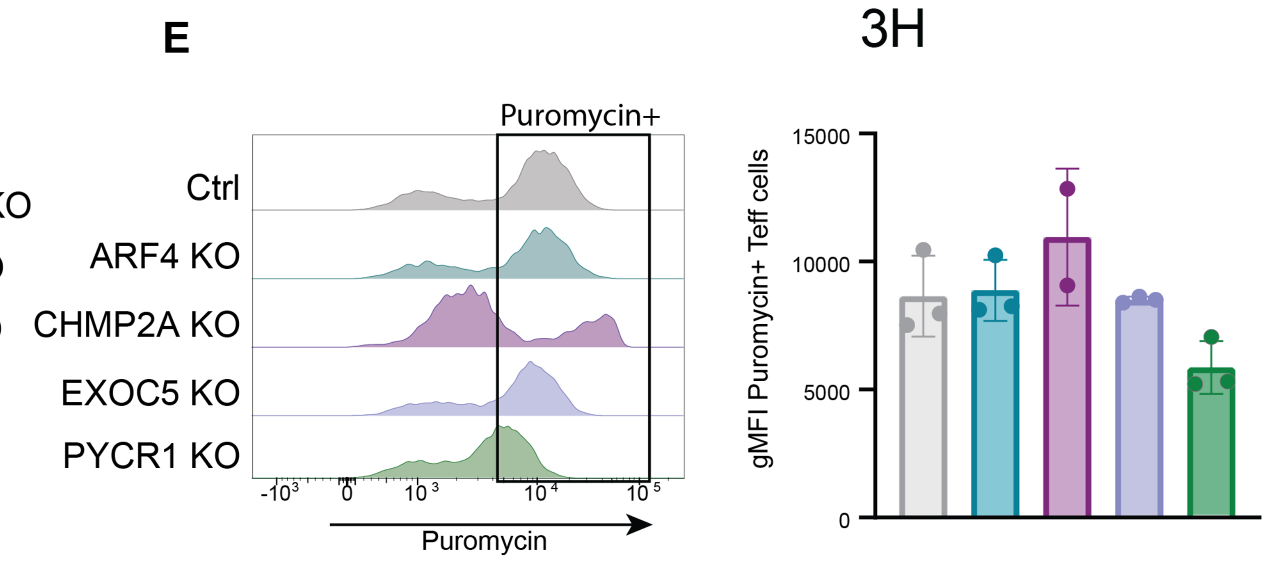

### Supplementary Fig.4



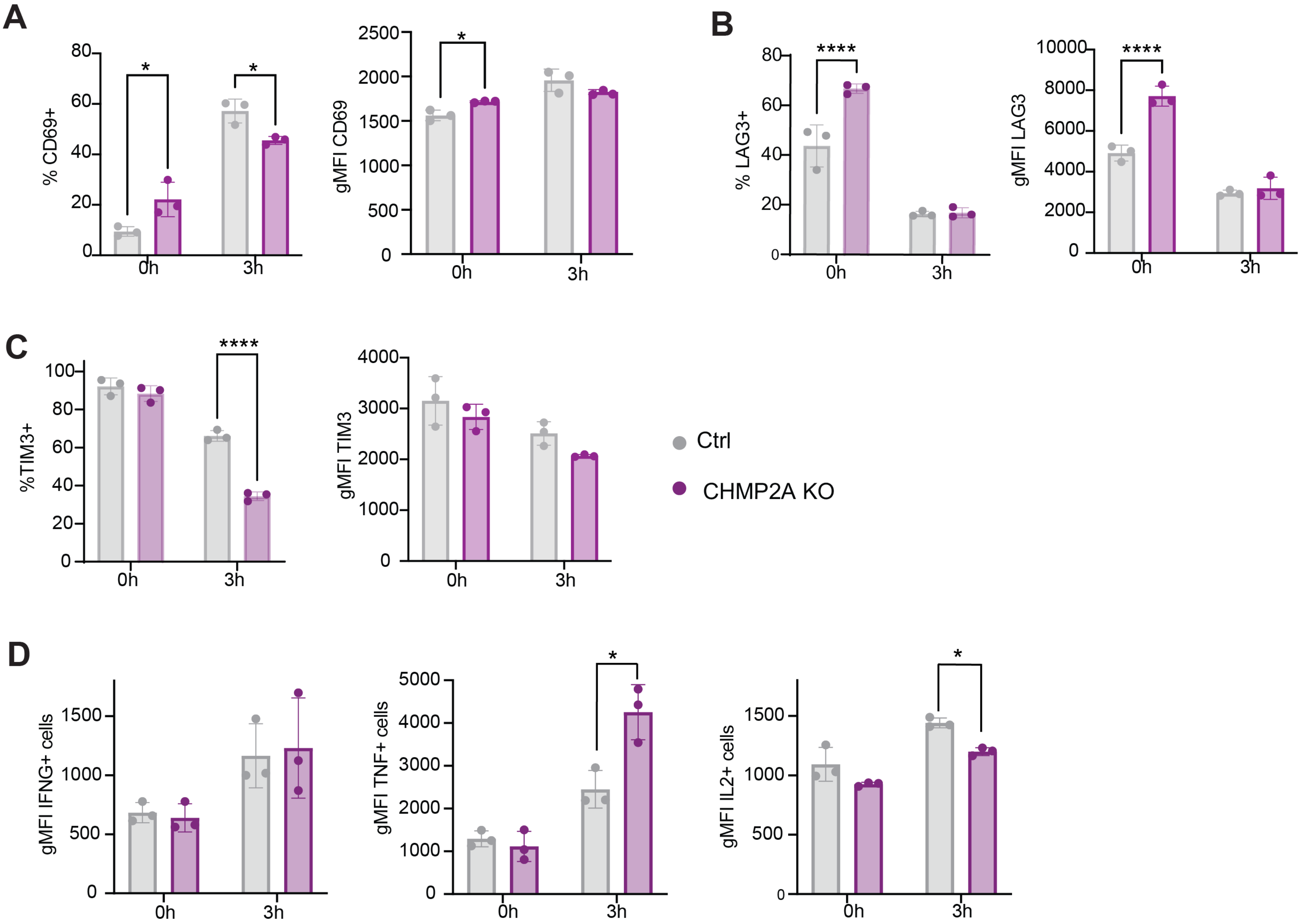

### Suppl. Fig. 5


Lattanzio et al.


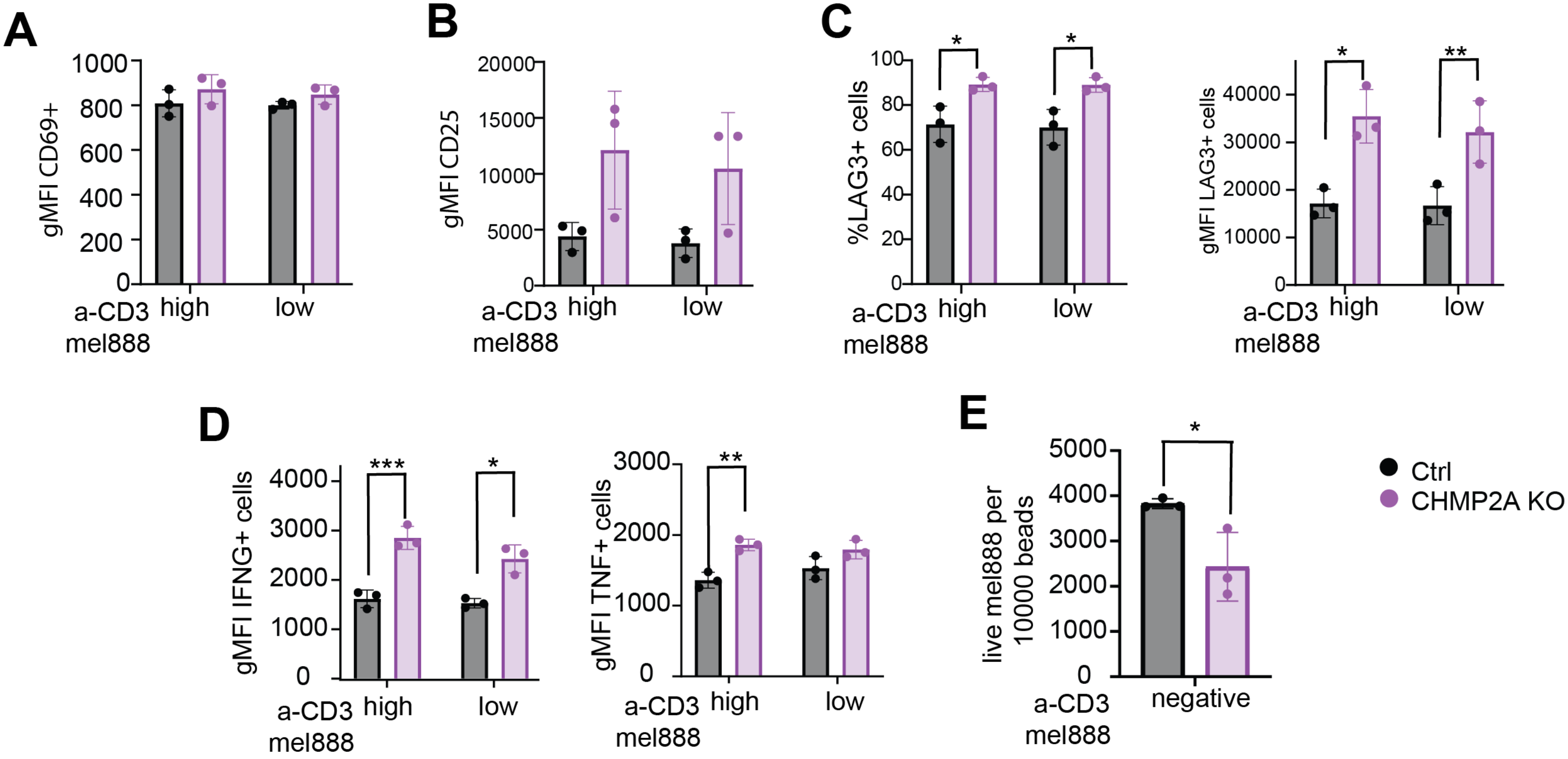




Generated by PDFengine · 2026-11-30T09:14:51Z · Verify at pdfen.com/verify/6YCJRTD3KD
